# A hexose phosphate utilization cluster enables targeted enrichment of *Phocaeicola vulgatus* in gut microbial communities

**DOI:** 10.64898/2026.12.07.772071

**Authors:** Surya Tripathi, Benjamin L. Weinberg, Valentine V. Trotter, Morgan N. Price, Hans K. Carlson, Alexey Kazakov, Ava K. Wilke, Saria McKeithen-Mead, Achuthan Ambat, Anthony L. Shiver, Steven K. Higginbottom, Justin L. Sonnenburg, Kerwyn Casey Huang, Adam M. Deutschbauer

## Abstract

Identifying metabolic capabilities that distinguish gut bacterial species could enable targeted manipulation of microbiome composition. Here, we used randomly barcoded transposon sequencing (RB-TnSeq) to profile gene fitness in *Phocaeicola vulgatus* across 38 carbon substrates, including simple sugars, human milk oligosaccharides, and sugar phosphates, and in mice fed two different diets. These experiments revealed diet-dependent differences in the importance of sialic acid and N-acetyl-D-galactosamine metabolism for *P. vulgatus* fitness *in vivo*. The *in vitro* screen also identified a previously uncharacterized three-gene hexose-phosphate (HXP) utilization cluster encoding a porin, phosphatase, and putative regulatory protein. Expression of two HXP genes was induced by glucose-6-phosphate, and deletion of the cluster abolished growth on this substrate. Moreover, transferring the cluster to *Bacteroides thetaiotaomicron*, which cannot natively utilize hexose phosphates, conferred the ability to grow on multiple hexose phosphates. Comparative genomics revealed that the HXP cluster is rare among gut Bacteroidota and largely restricted to *P. vulgatus* and *Phocaeicola dorei.* Supplementation with hexose phosphates selectively enriched *P. vulgatus* in a complex synthetic gut community *in vitro*, with the HXP cluster providing a competitive advantage under these conditions. Together, these findings demonstrate how species-restricted metabolic capabilities can be leveraged to selectively enrich target members of gut communities.

## Introduction

The human gut is a densely partitioned habitat in which resident bacteria occupy distinct metabolic niches, utilizing dietary and host-derived nutrients and generating small molecules that shape host physiology and health^1,2^. Members of the phylum Bacteroidota dominate this community and are well-known for their extensive capacity to utilize complex carbohydrates through polysaccharide utilization loci (PULs)^3–7^, which are defined by presence of a SusCD transporter and frequently encode glycoside hydrolases. PULs also often contain sensors and regulators such as hybrid two-component systems (HTCS)^8^, extra-cytoplasmic function sigma (ECF-σ) or anti-σ factors, and single-protein systems such as SusR and AraC family regulators^9,10^. *Phocaeicola vulgatus* (*Pv*), formerly *Bacteroides vulgatus*^11^, is among the most prevalent (present in 99% of samples from the Human Microbiome Project^12^) and abundant human gut colonizers, reaching up to 10–15% relative abundance in individuals consuming Western diets^13–15^. However, *Pv* remains relatively understudied compared to other gut Bacteroidales species such as *Bacteroides thetaiotaomicron* (*Bt*) and *Bacteroides fragilis*^3,16,17^. Unlike the generalist fiber degraders *Bt* and *Bacteroides ovatus*, comparative functional profiling groups *Pv* together with its close relative *Phocaeicola dorei* (*Pd*) in the low-to-medium polysaccharide-degradation repertoire group^5,18^, suggesting that these species exploit alternative substrates to establish distinct metabolic niches and maintain high abundance within competitive gut communities.

Although hundreds of *Phocaeicola* genomes have been sequenced, gene-level mechanistic characterization of their physiology remains sparse. Previous studies have characterized a raffinose transporter^19^ and identified genes important for mouse colonization^20^, but systematic functional profiling of carbon utilization in this genus remains limited. Such a gene fitness map would resolve how *Phocaeicola* uses other, non-polysaccharide classes of carbon available in the gut, similar to how carbon metabolism has been delineated with genetics in *Bt*^3,21^. Potential substrates include simple sugars released during dietary polysaccharide breakdown, which can support cross-feeding^22^, and central carbon metabolism intermediates such as sugar phosphates, which accumulate to millimolar concentrations inside microbial and host cells^23,24^. Differences in the ability to utilize these compounds could provide opportunities for metabolic niche differentiation among gut bacteria.

A central motivation for characterizing species-restricted metabolic capabilities is the possibility of leveraging them to selectively modulate individual species within complex gut communities. Such capabilities could provide individual species with a competitive advantage when supplied with substrates that other community members cannot efficiently utilize. This concept has been demonstrated across a spectrum of substrate-species pairings. Commensal *Bacteroides* strains have been successfully engrafted in humanized mice harboring diverse gut communities by engineering a rare porphyran-utilization gene cluster combined with dietary porphyran administration^25^. *Bifidobacterium longum* subspecies *infantis* has stably engrafted as a probiotic in breastfed infants^26^, and microbiota-directed complementary foods have been deployed in randomized trials to shift multiple taxa in undernourished children^27^. Whether naturally occurring or engineered metabolic capabilities for utilizing simpler compounds, such as sugar phosphates, can similarly be leveraged to selectively enrich individual species within complex gut communities remain unclear.

Here, we carried out a chemical-genomics screen across 38 carbon substrates, including sugars, sugar phosphates, and human milk oligosaccharides, using a *Pv* randomly barcoded transposon-sequencing (RB-TnSeq) mutant library^19^. We demonstrated that *Pv* utilizes mucin-associated sugars *in vivo* in a diet-dependent manner. Additionally, we discovered a previously uncharacterized three-gene cluster for hexose phosphate utilization, which we refer to as the HXP cluster. Targeted genetics experiments established the importance of each HXP gene, and we showed that the HXP system can be transferred to a new host to confer hexose phosphate utilization. Finally, we showed that the HXP cluster is rare among gut Bacteroidota and that supplementation with hexose phosphates can selectively enrich *Pv* in a complex synthetic gut community.

## Results

### Fitness profiling of *P. vulgatus* on simple compounds reveals known and new catabolic genes *in vitro* and illustrates diet-dependent phenotypes *in vivo*

An RB-TnSeq library in *Pv* CL09T03C04 was previously described and used to identify the raffinose transporter *rafT*^19^. The library consists of 158,168 uniquely barcoded mutants distributed across the genome (**Figure S1**). To identify genes important for catabolism of simple carbon compounds, we used this RB-TnSeq library to carry out genome-wide fitness assays in minimal medium supplemented with a single carbon source and obtained fitness data for 38 compounds (**Table S1**) including hexoses, deoxyhexoses, pentoses, uronic acids, amino sugars, disaccharides, human milk oligosaccharides (HMOs), and sugar phosphates. Replicate gene-fitness profiles were highly correlated, with an average Pearson’s correlation coefficient of 0.844. In addition, we gavaged the *Pv* mutant library into mice fed either a regimes standard diet (SD) or a microbiota accessible carbohydrate (MAC)-deficient diet (MD) and collected feces daily for 7 days to determine whether carbon utilization genes *in vitro* also contributed to colonization fitness *in vivo* and whether their importance depended on diet (**Figure S2**).

The fitness of each gene was calculated as the weighted average of the log_2_ fold change in strain abundance at the end of an experiment relative to the start^28^. Across the *in vitro* carbon-source experiments, we identified substrate-specific fitness phenotypes^29^ in 139 genes, meaning that these genes exhibited fitness effects in only one or a few carbon sources (**Table S2**). Substrate-specific phenotypes are particularly useful for identifying genes involved in catabolism^29^. We also examined significant fitness phenotypes (|fitness| > 1, |t-score| > 4) for each substrate to identify additional genes missed by the specific phenotype analysis, identifying a total of 985 genes across the 38 substrates tested. *In vivo* gene-fitness profiles were initially similar between diets but began to diverge approximately 3–4 days after introduction of the mutant library (**Figure S2**), which occurred at the same time as the switch from SD to MD, suggesting that the time scale of nutrient turnover in the gut is several days. Fitness measurements were also more variable among mice fed MD than SD.

Overall, our fitness results were consistent with known biology^30,31^, while providing new insights, which we illustrate for several compounds (**Figure 1**). For D-xylose utilization, all known proteins involved in sensing, uptake, and catabolism exhibited strong and specific fitness phenotypes (**Figure 1A**). D-xylose is imported by XylE (AC8F3B_RS16880), isomerized into its keto form by XylA (AC8F3B_RS16405), and phosphorylated by XylB (AC8F3B_RS16410). The regulator XylR (AC8F3B_RS16415) is the first gene in the *xylRBA* operon and is important for fitness on xylose in *Pv*. Our fitness data are consistent with XylR acting as an activator of xylose catabolism rather than a repressor, as previously proposed based on comparative genomics^32^. The observed fitness phenotype is unlikely to result from polar effects on *xylBA*, as transposon insertions on both strands cause fitness defects. The transposon used to construct the *Pv* RB-TnSeq library contains a strong constitutive promoter that is expected to drive expression of downstream genes depending on insertion orientation^33^.

**Figure 1.**
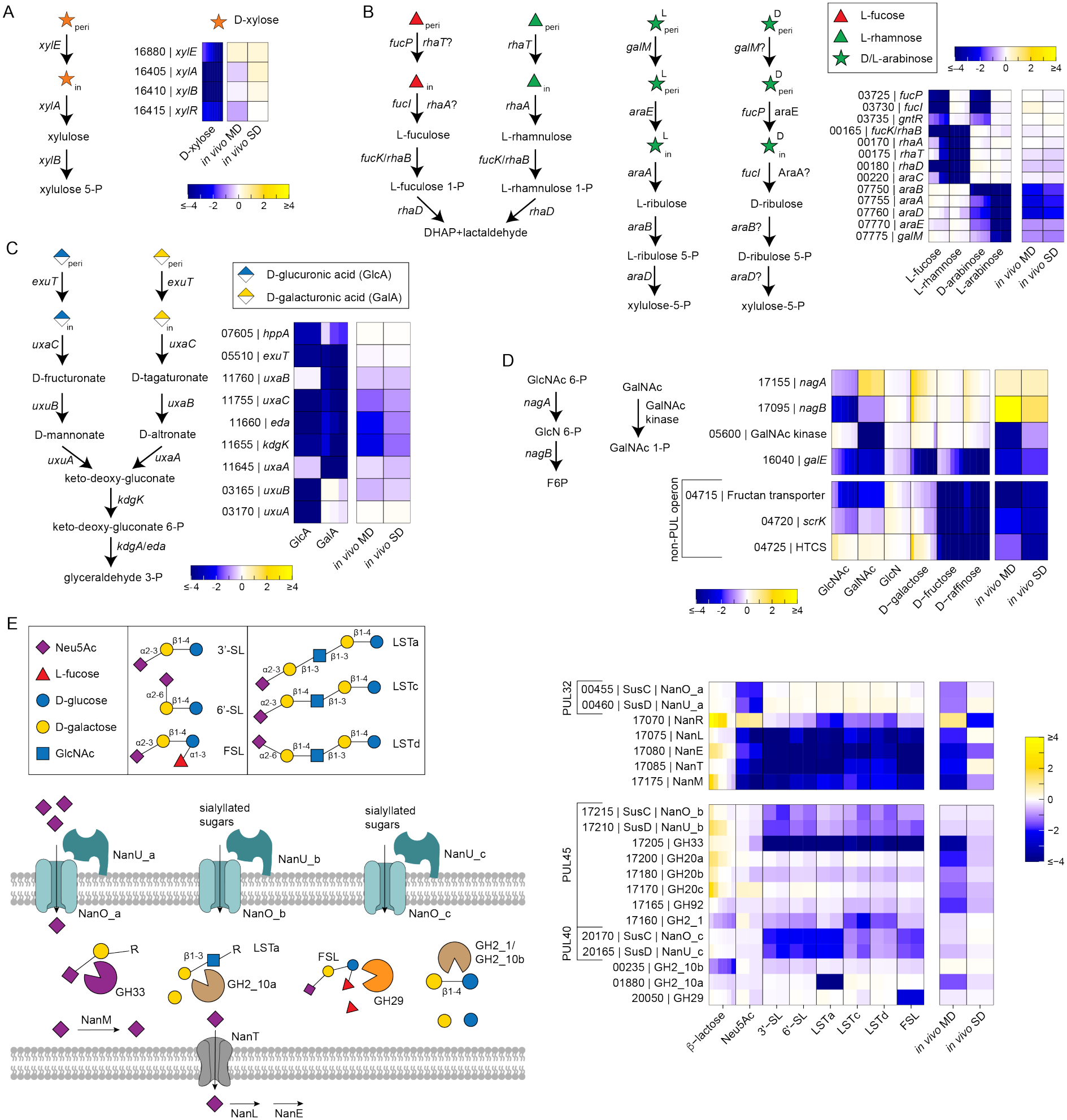
Fitness profiling of *P. vulgatus* on diverse carbon sources identifies known and previously uncharacterized catabolic genes. (**A-D**) In each panel, the left shows the inferred catabolic pathways for the indicated compounds, and the right shows heatmaps of gene fitness values for manually curated sets of genes following growth on these substrates *in vitro* and in mice fed a MAC-deficient (MD) or standard diet (SD). Gene fitness represents the normalized log_2_ change in relative abundance of transposon mutants during growth selection, with negative values indicating fitness defects. Genes are labeled with abbreviated locus IDs (all preceded by AC8F3B_RS). All *in vitro* replicates are shown; *in vivo* fitness values are averaged across mice and days 4–7 of colonization. *In vitro* fitness assays were conducted with 10–20 mM of the indicated carbon sources. Monosaccharide symbols follow the Symbol Nomenclature for Glycans (SNFG)^41^. (**A**) D-xylose. (**B**) L-fucose, L-rhamnose, and D/L-arabinose. (**C**) D-glucuronic acid (GlcA) and D-galacturonic acid (GalA). (**D**) N-acetyl-D-glucosamine (GlcNAc) and N-acetyl-D-galactosamine (GalNAc). (**E**) (Left) Proposed model of sialic acid (Neu5Ac) and sialylated oligosaccharide metabolism in *Pv*, based on prior knowledge and gene fitness data. Structures of the tested sialylated oligosaccharides are shown using SNFG symbols. The model depicts proposed steps in substrate uptake, glycosidic bond cleavage, and subsequent catabolism, with candidate proteins and bonds cleavage sites indicated. (Right) Heatmap of fitness values for a manually curated set of *Pv* genes following growth on β-lactose, Neu5Ac, 3’-sialyllactose (3’-SL), 6’-sialyllactose (6’-SL), sialyllacto-N-tetraose a (LSTa), sialyllacto-N-tetraose c (LSTc), sialyllacto-N-tetraose d (LSTd), fucosylsialyllactose (FSL), and in mice fed MD or SD. *In vitro* fitness assays were conducted with 5 mM Neu5Ac, 10–20 mM β-lactose, or 10 mg/mL of the indicated human milk oligosaccharide.

We outlined catabolic pathways for L-fucose, L-rhamnose, D/L-arabinose, D-glucuronic acid (GlcA), D-galacturonic acid (GalA), N-acetyl-D-glucosamine (GlcNAc), and N-acetyl-D-galactosamine (GalNAc) (**Figure 1B-D**). In most instances, catabolic enzymes exhibited strong, statistically significant fitness phenotypes (t-score > 4), suggesting limited functional redundancy under the tested conditions. For example, GalM (AC8F3B_RS07775) is predicted to catalyze the interconversion of L-arabinose anomers, facilitating import into the periplasm. Interestingly, this protein was only slightly important for fitness on D-arabinose in *Pv*, unlike its homolog in *Bt*^3^. Because these pathways share metabolic intermediates, certain proteins were important for utilization of more than one compound. For example, the L-fucose metabolism genes fucose permease (*fucP*; AC8F3B_RS03725) and fucose isomerase (*fucI*; AC8F3B_RS03730) were also important for D-arabinose metabolism (**Figure 1B**). We also identified novel phenotypes for genes outside the immediate catabolic pathway, including a Na^+^-translocating pyrophosphatase (*hppA*; AC8F3B_RS07605) important for GlcA and GalA utilization (**Figure 1C**). We next examined whether these metabolic pathways contributed to mouse gut colonization under SD and MD conditions. Components of the D-fructose, D/L-arabinose, GlcA, and GalA pathways contributed to fitness in mice (**Figure 1**), consistent with the availability of these compounds or related metabolites under both diets. In contrast, pathways for D-xylose, L-fucose, and L-rhamnose catabolism were dispensable under the tested *in vivo* conditions.

Sialic acid (Neu5Ac), GlcNAc, and GalNAc are components of host mucin glycans^6,34^, and genes involved in their metabolism exhibited diet-dependent fitness phenotypes *in vivo* (**Figure 1D-E**). *Bt* is unable to metabolize Neu5Ac but has been shown to cleave it from mucins *in vivo*^35^, whereas *Pv* can utilize Neu5Ac *in vitro*^20^ and exhibits sialidase activity *in vivo*^36^. Our *in vitro* fitness data suggest that Neu5Ac is imported into the periplasm by NanOU_a (a SusCD system, PUL32 in *Pv*^37^), converted to its beta form by NanM, imported into cytoplasm by NanT, and metabolized by NanL and NanE (the *nanR*, *nanM*, and *nanLET* genes were described previously in *B. fragilis in vitro*^38^). These genes exhibited stronger fitness defects in MD-fed than SD-fed mice (**Figure 1E**), suggesting increased dependence on host-derived compounds under MD conditions. The putative repressor NanR exhibited a positive fitness phenotype during growth on Neu5Ac *in vitro* and in MD-fed mice, but a negative fitness phenotype in SD-fed mice. This pattern is consistent with a fitness cost associated with constitutive expression of the sialic acid utilization pathway when the substrate is less available. We also identified significant fitness defects in Neu5Ac metabolism genes and NanOU_b (PUL45, an HMO PUL described in *P. dorei*^39^), and NanOU_c (PUL40) SusCD systems during growth on the sialylated HMOs 3’-SL, 6’-SL, LSTa, LSTc, LSTd, and FSL (**Figure 1E**). The greater importance of sialidase (GH33) in MD-fed mice is consistent with increased utilization of sialic acid released from host mucins. PUL45 in *Pv* contains multiple GH20 genes that were more important under MD than SD, consistent with the role of these enzymes in metabolizing host-derived glycans^40^. We also identified the GalNAc kinase in *Pv* (AC8F3B_RS05600), homologous to BT4240 (68% identity, 99% coverage) in *Bt*^34^, which was also more important for fitness in MD-fed mice than SD-fed mice. Together, these results suggest that *Pv* increasingly relies on host-derived nutrients when dietary polysaccharides are limited.

Lastly, the *in vitro* fitness experiments revealed specificity of glycoside hydrolases toward glycosidic linkages (**Figure 1E**). For example, GH2_10a was important for fitness on LSTa but not LSTc, LSTd, or β-lactose, consistent with a role in cleaving the β1-3 linkage between GlcNAc and D-glucose. *Pv* encodes three GH29 α-fucosidases, but only one (AC8F3B_RS20050) exhibited fitness defects on FSL. GH2_10b and GH2_1 were implicated in β1-4 linkage cleavage in lactose. Based on these data, we propose a schematic model of how these compounds are transported and metabolized by *Pv* (**Figure 1E**).

### Identification of a novel hexose phosphate utilization pathway in *Pv*

We identified a three-gene cluster in *Pv* (AC8F3B_RS20045, AC8F3B_RS20040, and AC8F3B_RS20035) that was specifically required for fitness on glucose-6-phosphate (G6P), but not on any of the other non-sugar-phosphate substrates tested (**Figure 2A**). All three genes exhibited strong fitness defects on G6P (average fitness < –4 across 4 replicate experiments) but no detectable phenotype on glucose (average fitness ∼0). The three genes also exhibited significant defects on D-mannose-6-phosphate (M6P) and D-fructose-6-phosphate (F6P), while two of them showed mild albeit significant fitness defects on D-glucosamine-6-phosphate (GlcN6P) (**Figure 2B**). *Pv* did not grow on xylose-5-phosphate or D-glyceraldehyde-3-phosphate. Although the GlcNAc6P experiments did not meet our quality-control criteria, one replicate with sufficient barcode coverage showed similar fitness defects. We therefore named this system the HXP (hexose phosphate) utilization cluster and the genes *hxpR* (AC8F3B_RS20045), *hxpB* (AC8F3B_RS20040), and *hxpA* (AC8F3B_RS20035). Interestingly, disruption of *hxpB* conferred a fitness advantage on Gal1P, potentially reflecting increased expression of the downstream *hxpA* from the transposon promoter (**Figure S3**). In *Pv*, the phosphatase activity on Gal1P is likely carried out by the alkaline phosphatase AC8F3B_RS04320 (PhoA homolog), which exhibited a strong fitness defect. Overall, components of the HXP system were important for utilization of all tested hexose monophosphates, with *hxpA* and *hxpR* important across all these substrates (**Figure 2B**). However, we did not detect significant fitness defects for the HXP genes in mice fed either SD or MD (**Figure 2A**).

**Figure 2.**
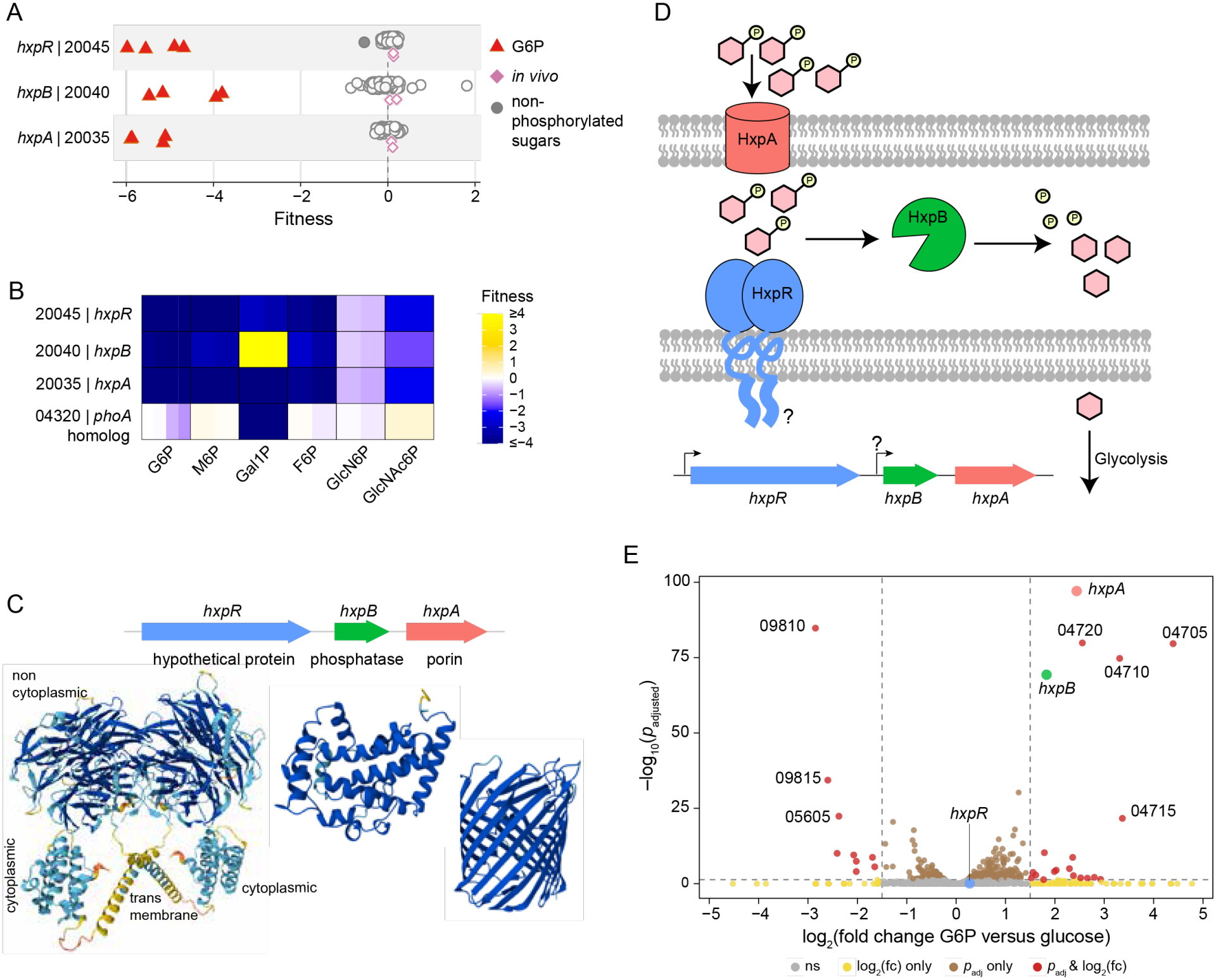
The HXP system for hexose phosphate catabolism. (**A**) Gene fitness values for *hxpRBA* across *in vitro* and *in vivo* experiments. The *hxpRBA* genes exhibit strong fitness defects during growth on G6P but not on the non-phosphorylated carbon sources tested or under the two *in vivo* dietary conditions. Points are vertically jittered for visualization. Open symbols indicate fitness values with |*t*|<4, whereas filled symbols indicate values with |*t*|>4. (**B**) Heatmap showing gene fitness values for the *Pv hxpRBA* genes and a predicted alkaline phosphatase (AC8F3B_RS04320, PhoA homolog) during growth on different hexose phosphates: G6P, glucose-6-phosphate; M6P, D-mannose-6-phosphate; Gal1P, D-galactose-1-phosphate; F6P, D-fructose-6-phosphate; GlcN6P, glucosamine-6-phosphate; GlcNAc6P, N-acetyl-glucosamine-6-phosphate. (**C**) HXP cluster architecture and predicted protein structures generated using AlphaFold 3. Structures are colored by per-residue confidence (pLDDT): dark blue, very high (>90); light blue, confident (70–90); yellow, low (50–70); orange, very low (<50). HxpR is shown as a dimer. (**D**) Proposed model of hexose phosphate utilization in *Pv*, in which HxpA facilitates outer membrane transport, HxpB mediates periplasmic dephosphorylation, and HxpR may participate in regulation of the cluster. (**E**) Differential gene expression analysis comparing *Pv* growth on G6P versus glucose as the sole carbon source, based on RNA-seq data (*n*=2 biological replicates per condition). log_2_ fold change (G6P relative to glucose) is shown on the *x*-axis, and – log_10_(adjusted *p-*value) is shown on the *y*-axis. Gray dashed lines indicate the thresholds |log_2_(fold change)| = 1.5 and adjusted *p* = 0.05. Gray points indicate genes meeting neither threshold; yellow points indicate genes exceeding the fold-change threshold but not the adjusted *p*-value threshold; brown points indicate genes meeting the adjusted *p*-value threshold but not the fold-change threshold; and red points indicate genes meeting both thresholds. Four genes in the *Pv* fructan utilization cluster are also labeled.

Genomic analysis revealed that the three HXP genes share the same transcriptional orientation and may form an operon (**Figure 2C**). All three proteins contain predicted signal peptides (determined by Phobius^42^), consistent with their localization to the cell envelope. The first protein in the cluster (AC8F3B_RS20045; HxpR) has no experimentally characterized homologs^43^ or significant matches to Pfam domains^44^. An AlphaFold3-predicted dimeric structure of HxpR^45^ suggests the presence of a periplasmic sensor domain similar to those found in hybrid two-component systems in *Bacteroides*^8^; the Conserved Domains Database^46^ also annotates a periplasmic ligand-binding sensor domain (COG3292). Uniprot annotates HxpR as a two-component LuxR-type protein (Uniprot ID I9U7L5)^47^, but HxpR lacks an apparent DNA-binding domain (**Figure 2C**) and the canonical histidine kinase domain of typical two-component systems. These features suggest that HxpR may represent an unusual class of regulatory protein. The second protein (AC8F3B_RS20040; HxpB) is a predicted nonspecific acid phosphatase (PF01569: PAP2)^44^. Homologs have been reported to exhibit phosphotransferase activity on mannose^48^ and nucleosides^49^, and phosphatase activity on polyphosphate^50^. A homolog in *Lysobacter_J soli* OAE881 (ABIE51_RS17620; 43% identity, 83% coverage) is also important for fitness on G6P (unpublished data). The third protein (AC8F3B_RS20035; HxpA) has the characteristic cylindrical β-barrel structure of a porin and contains the same Pfam domain (PF07396) as OprO of the OprO_P system in *Pseudomonas aeruginosa*, which is responsible for polyphosphate acquisition under low-phosphate conditions^51^. HxpA is homologous to a predicted polyphosphate uptake protein from *B. fragilis* YCH46 (BF2289; 32% identity, 98% coverage), which is mildly induced in a Δ*phoB* strain grown under low-phosphate conditions^52^ but is not adjacent to other HXP genes in *B. fragilis*.

Based on the predicted functions and localization of these proteins, we propose that HxpA transports hexose phosphates across the outer membrane, HxpB or the PhoA homolog removes the phosphate group in the periplasm, and the inner-membrane protein HxpR regulates the system (**Figure 2D**). The importance of fructokinase (AC8F3B_RS04720) for utilization of both fructose and F6P is consistent with a model in which F6P is dephosphorylated before entering the cytoplasm. The HXP system therefore represents a previously uncharacterized hexose phosphate utilization system that is distinct from systems such as UhpABCT or AfuABC described in Proteobacteria^53–56^.

### G6P upregulates HXP genes *in vitro*

We next asked whether G6P regulates expression of the HXP cluster. To address this, we performed RNA-Seq on wild-type (WT) *Pv* cells grown in defined medium with either glucose or G6P as the sole carbon source. We identified 29 significantly differentially expressed genes between the two conditions (|log_2_(fold change)| > 1.5, *p*_adj_ < 0.05; **Table S3**). Expression of *hxpA* and *hxpB* increased 5.43-fold and 3.56-fold, respectively, during growth on G6P relative to glucose (**Figure 2E**), demonstrating that expression of these HXP genes responds to the available carbon source. Four additional genes were significantly induced during growth on G6P but were not important for G6P utilization based on the fitness data. Instead, these genes belong to the fructan utilization cluster in *Pv* and exhibit fitness defects during growth on fructose and raffinose (**Figure S4**). *hxpR* did not exhibit significant induction (1.23-fold based on raw counts) on G6P relative to glucose. Inspection of the upstream regions revealed a putative promoter-like sequence upstream of *hxpR*, with TTTC^16,57^ (-33) and TATATTTGC (–7) elements located 79 nucleotides upstream of the start codon. A second putative promoter-like sequence, consisting of TTTC (–33) and TACTTTTGT (–7) elements, was identified approximately 114 nucleotides upstream of *hxpB*, suggesting a possible internal promoter, whereas no promoter-like sequence was identified upstream of *hxpA*. Together, these observations suggest that *hxpR* and *hxpBA* may be transcribed separately. The lack of *hxpR* induction is consistent with observations of other regulatory systems in *Bt*, in which the regulator itself is not induced by its putative ligand^58^. Overall, these results indicate that expression of *hxpA* and *hxpB* is responsive to G6P availability and suggest that the HXP cluster contains distinct transcriptional units.

### All components of the HXP system are important for hexose phosphate utilization

To validate the role of the HXP system in G6P utilization, we generated targeted deletions of the entire cluster and each of its three genes. Using a CRISPR-FnCpf1 system, we generated a clean deletion of the entire HXP cluster with a guide RNA targeting the first gene and homology arms flanking the cluster^59^, which we validated by PCR (**Figure S5**). We then carried out growth assays in minimal medium supplemented with either glucose or G6P as the sole carbon source. Wild-type *Pv* grew on both glucose and G6P, whereas the HXP deletion mutant showed no appreciable growth on G6P (**Figure 3A**). To complement this deletion, we introduced the entire three-gene HXP cluster into a chromosomal phage attachment (*att*) site using a previously described pNBU2-derived system^60^ (**Figure S5**). Reintroducing the HXP cluster restored growth on G6P to a level comparable to WT (**Figure 3A**).

**Figure 3.**
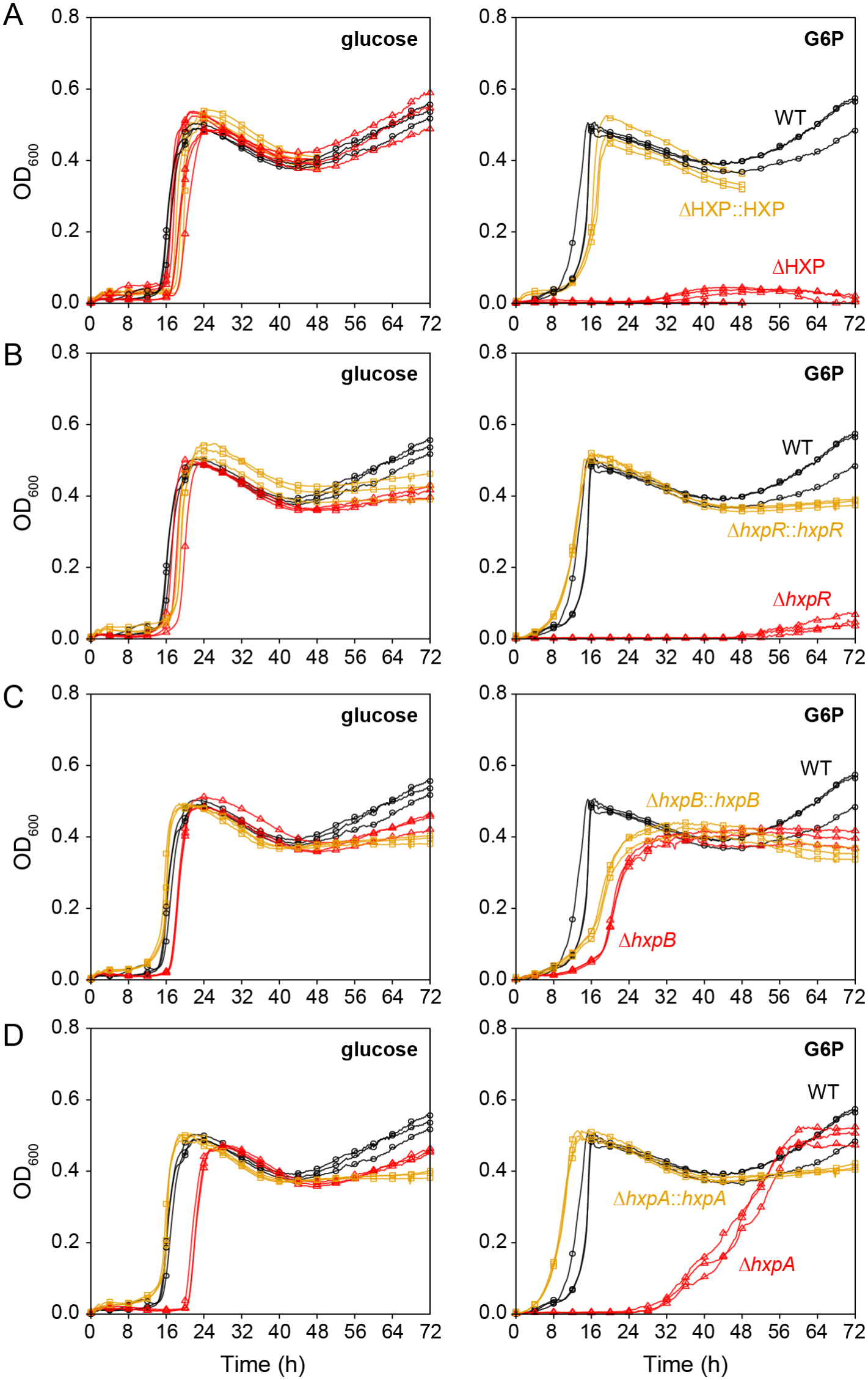
Targeted genetic analysis of the HXP system. (**A-D**) Growth curves of wild-type *Pv*, deletion mutants, and their complemented strains in VB_lowCys minimal medium supplemented with either 10 mM glucose (left) or 10 mM G6P (right) as the sole carbon source. Individual replicate growth curves (3–6 per strain and condition) are shown. (**A**) Deletion of the entire HXP cluster (ΔHXP). (**B**) Deletion of *hxpR*. (**C**) Deletion of *hxpB*. (**D**) Deletion of *hxpA*.

To determine the importance of individual HXP genes, we generated targeted deletions of *hxpR, hxpB,* and *hxpA* using the CRISPR-FnCpf1 system. Deletion of *hxpR* abolished detectable growth on G6P, phenocopying deletion of the entire HXP cluster, and growth was restored by complementation at the chromosomal *att* site (**Figure 3B**). In contrast, the individual deletion phenotypes of *hxpA* and *hxpB* were less severe. Deletion of *hxpB* caused a modest increase in lag time during growth on G6P, which was partially rescued by complementation (**Figure 3C**). This finding is consistent with an alternative phosphatase, potentially the PhoA homolog identified in our fitness screen, supporting G6P utilization in the absence of HxpB. Deletion of *hxpA* caused a substantial increase in lag time during growth on G6P, which was fully rescued by complementation at the *att* site (**Figure 3D**). The delayed but eventual growth of the *hxpA* mutant on G6P is consistent with the presence of an alternative, less efficient uptake pathway in *Pv*. Because delays in growth can produce substantial competitive disadvantages in pooled assays such as RB-TnSeq, these results highlight the importance of complementing genome-wide fitness measurements with growth assays of individual deletion mutants.

### The HXP utilization pathway is rare and important for fitness in *Pv and P. dorei*

To determine the conservation of the HXP system, we searched for homologs of its three components across the order Bacteroidales. We searched each protein against the fast.genomics database, which contained 1,884 high-quality Bacteroidales genomes spanning 45 families, 138 genera, and 651 species, with 1–10 strains representing each species^61^. For this analysis, we defined potential homologs as proteins with at least 30% sequence identity and 50% query coverage. Using these thresholds, we identified HxpR homologs in only six species: *Pv* (9/10 genomes), *P. dorei* (10/10), *Bacteroides helcogenes* (1/1), *Bacteroides neonati* (2/2), *Bacteroides ovatus* (1/9), and *Culturomica lanea* (6/6). HxpB and HxpA homologs were more prevalent, occurring in 73 and 86 species, respectively (**Table S4**). Conservation of HXP cluster synteny, including an *hxpR* homolog, was rare among the Bacteroidales genomes examined and was observed only in *Pv*, *P. dorei*, *B. helcogenes*, and *B. neonati* (**Figure 4A)**.

**Figure 4.**
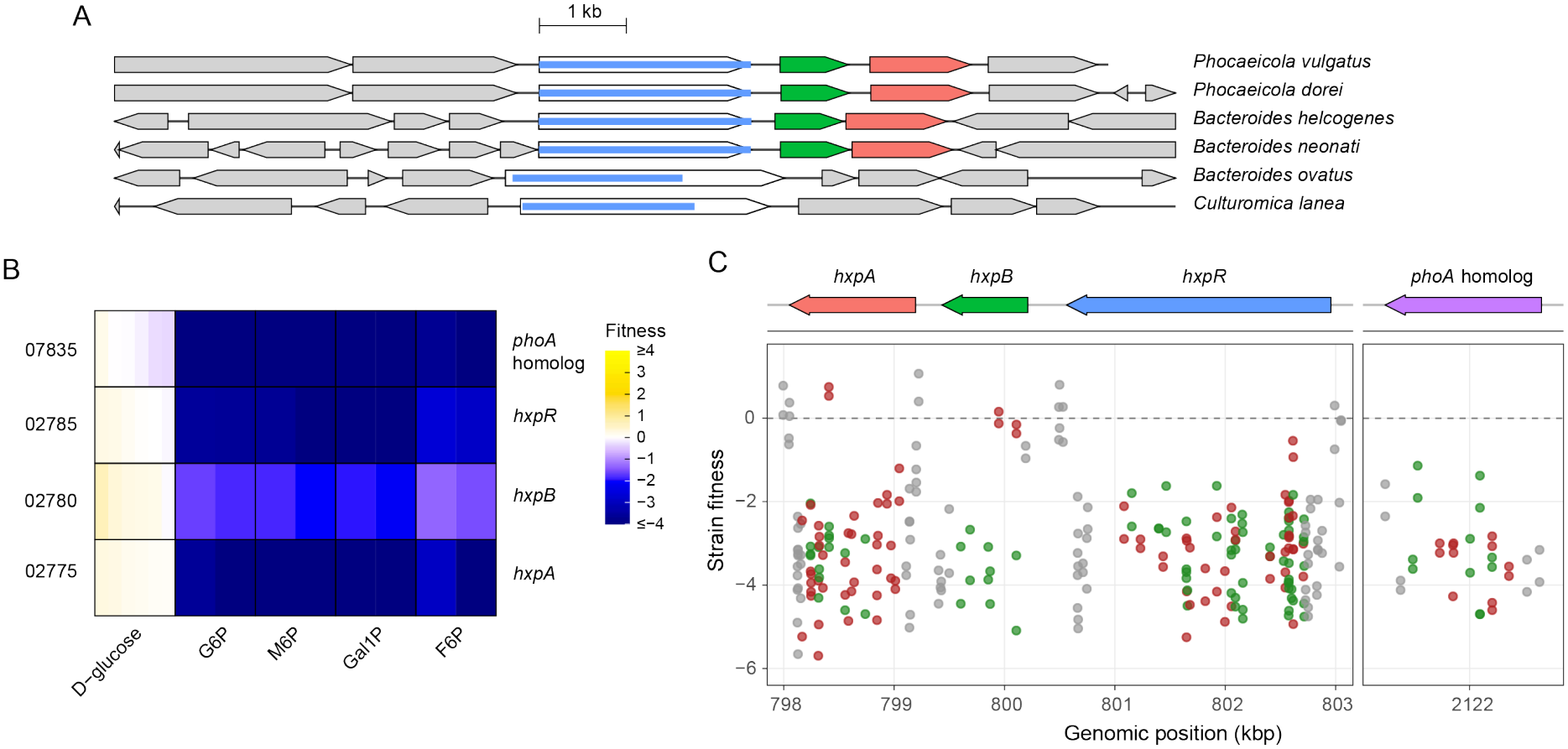
Conservation of the HXP system. (**A**) Gene neighborhood comparison of HxpR homologs identified across Bacteroidales using fast.genomics^61^ (E <10^-3^, at least 30% sequence identity and 50% query coverage). HxpR homologs are shown in white, HxpB homologs in green, HxpA homologs in peach, and neighboring genes in gray. Blue lines within the HxpR homologs indicate regions aligned to the *Pv* HxpR query. Alignments were computed using MUSCLE3 with fast settings (-maxtiters 2 -maxmb 1000), using only the regions homologous to the *Pv* HxpR query. (**B**) Heatmap showing gene fitness values for the HXP homologs in *Pd* and a separate predicated alkaline phosphatase (PhoA homolog). Individual experiments are shown for glucose (six experiments) and G6P, M6P, Gal1P, and F6P (two experiments each) as sole carbon sources. Gene labels include abbreviated locus IDs (leaving out the ABI39_RS prefix). (**C**) Fitness values of individual transposon insertion mutants within and surrounding the four genes implicated in G6P utilization in *Pd* (data from two experiments). Insertions within the central 80% (10–90% of coding sequence length) of each gene were used to calculate gene fitness values and are shown in green (positive-strand insertions) or red (negative-strand insertions). Gray points indicate insertions outside this region or in intergenic regions.

To determine whether the HXP system contributes to hexose phosphate utilization beyond *Pv*, we generated an RB-TnSeq mutant library in *P. dorei* (*Pd*) CL03T12C01 containing 98,520 uniquely barcoded transposon insertion distributed across the genome (**Figure S6**). We carried out genome-wide fitness assays in defined medium containing either glucose or individual hexose phosphates as the sole carbon source. Homologs of HxpR (ABI39_RS02785) and HxpA (ABI39_RS02775) exhibited significant fitness defects on G6P, M6P, Gal1P, and F6P relative to glucose, whereas the HxpB homolog (ABI39_RS02780) exhibited weaker, nonsignificant fitness effects (**Figure 4B**). Examination of individual transposon insertions within *hxpB* during growth on G6P suggested that the weak fitness phenotype may result from polar effects on downstream *hxpA* expression. Insertions oriented such that the transposon promoter drives downstream gene expression did not exhibit fitness defects (**Figure 4C**). In addition, ABI39_RS02780 is annotated in RefSeq as a pseudogene because of a predicted frameshift. In contrast, a predicted alkaline phosphatase (PF00245), encoded by ABI39_RS07835, exhibited significant fitness defects on the tested hexose phosphates relative to glucose (**Figure 4C**). ABI39_RS07835 contains a predicted signal peptide, consistent with a periplasmic function, but unlike HxpB is homologous to PhoA-like alkaline phosphatases, including BF0480 from *B. fragilis* YCH46 (59% identity, 99% coverage), which is induced under phosphate-limited conditions^52^. The corresponding *Pv* alkaline phosphatase is 99% identical to ABI39_RS07835. Given the near identity of these phosphatases, the different fitness phenotypes in *Pv* and *Pd* may reflect reduced or absent HxpB function in *Pd*, consistent with its pseudogene annotation. These results suggest that although the HXP cluster is conserved in *Pd*, its components do not necessarily function equivalently in the two species.

To determine the prevalence of HXP genes within *Pv* and *Pd*, we queried the NCBI RefSeq database using GTDB taxonomy. In *Pv*, HxpR was present in 330/364 genomes (90.7%), HxpB in 360/364 (98.9%), and HxpA in 301/364 (82.7%), with at least 96.5% sequence identity to the corresponding proteins from *Pv* CL09T03C04. The HXP genes were even more prevalent among *Pd* genomes (HxpR: 102/104, HxpB: 101/104, HxpA: 104/104), with at least 99.6% identity to the corresponding reference proteins. In *Pv* and *Pd* genomes containing all three genes, their synteny was conserved, demonstrating the high degree of conservation of the cluster in these species. Overall, these results demonstrate that the HXP system is highly conserved in *Pv* and *Pd* but is rare among other Bacteroidales.

### The HXP system is sufficient to confer hexose phosphate utilization

Given the relative simplicity of the HXP system and its rarity among gut Bacteroidales, we asked whether introducing the cluster into a bacterium unable to utilize hexose phosphates could confer this metabolic capability. To test this, we used the model gut bacterium *Bt* VPI-5482^3,16^, which cannot grow on the tested hexose phosphates as sole carbon sources (**Figure 5**). We cloned the *Pv* HXP cluster under the control of the *Bt rpoD* promoter into pNBU2-ermG^60^ and integrated the construct at the *Bt* chromosomal phage attachment (*att*) site. Integration of the HXP cluster did not affect growth on the corresponding non-phosphorylated sugars (**Figure 5A-E**). In contrast, the engineered *Bt* strain grew robustly on G6P, F6P, Gal1P, and GlcN6P, but did not exhibit appreciable growth on GlcNAc6P. Thus, introducing the HXP cluster into *Bt* is sufficient to confer utilization of multiple hexose phosphates, demonstrating that this compact genetic system can transfer a metabolic capability between gut bacterial species.

**Figure 5.**
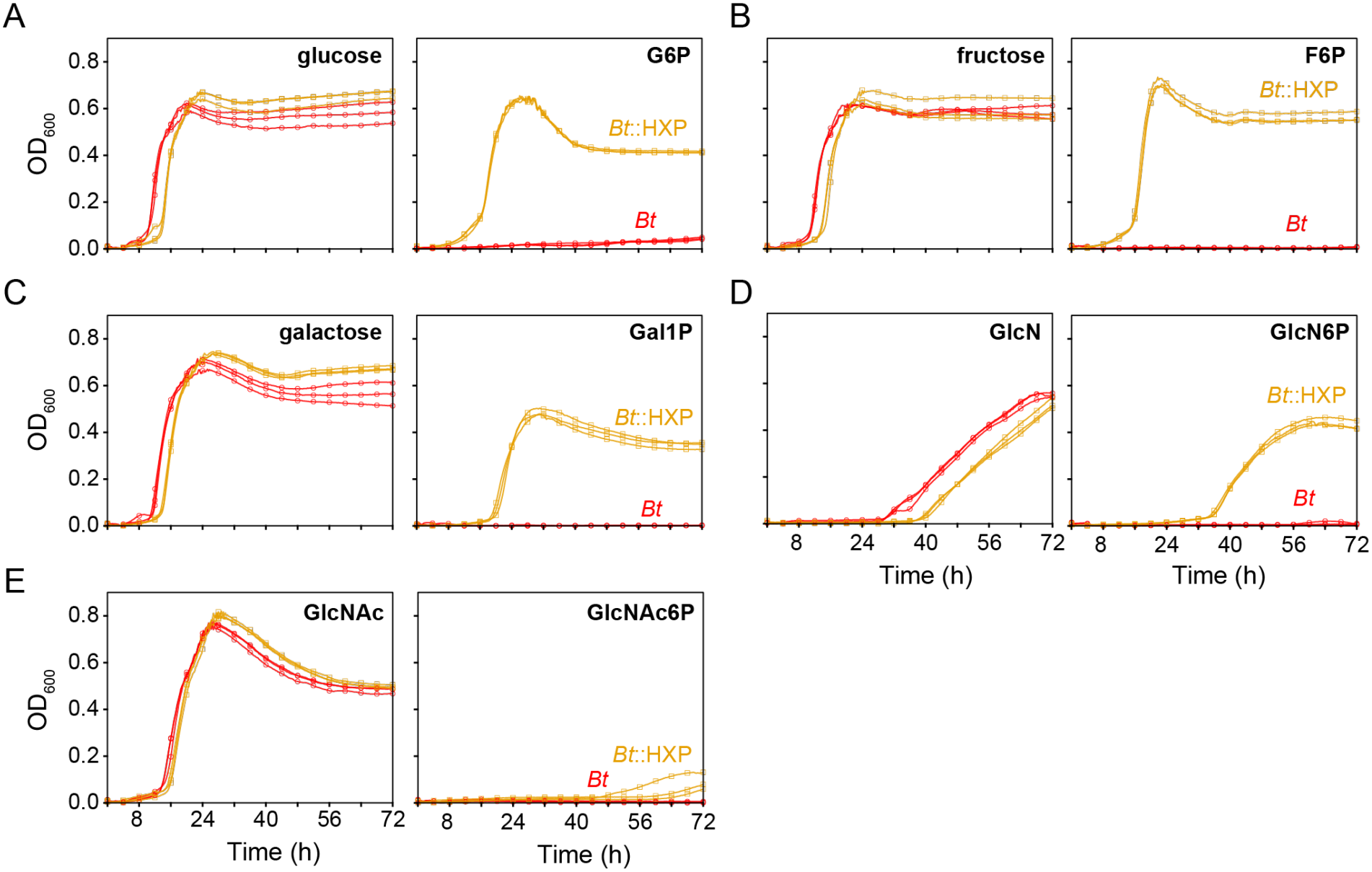
**The HXP system confers hexose phosphate utilization on *Bt.*** (**A-E**) Growth curves of wild-type *Bt* (red) and engineered *Bt* carrying the *Pv* HXP cluster integrated into the chromosome (orange) in minimal medium supplemented with the indicated non-phosphorylated sugar (left) or corresponding sugar phosphate (right) as the sole carbon source. All assays were performed with 20 mM of the indicated substrate. Individual replicate growth curves (3–6 per strain and condition) are shown. (**A**) D-glucose and D-glucose-6-phosphate (G6P). (**B**) D-fructose and D-fructose-6-phosphate (F6P). (**C**) D-galactose and D-galactose-1-phosphate (Gal1P). (**D**) D-glucosamine (GlcN) and D-glucosamine-6-phosphate (GlcN6P). (**E**) N-acetyl-D-glucosamine (GlcNAc) and N-acetyl-D-glucosamine-6-phosphate (GlcNAc6P).

### The HXP cluster is more important for carbon utilization than phosphorus utilization

Given the role of the HXP system in hexose phosphate utilization, we asked whether it also contributes to phosphorus acquisition. We first established phosphorus-limited growth conditions using a modified defined medium lacking added phosphate (VB_noPhosphate) and confirmed that supplementation with phosphorus sources substantially increased *Pv* growth. Although some growth occurred without added phosphate, supplementation with phosphorus sources often increased growth by approximately an order of magnitude (**Figure S7**). A previous study of PhoB in *B. fragilis* also reported growth in minimal medium without added phosphate^52^, highlighting the difficulty of completely eliminating phosphorus from defined media used to culture gut bacteria.

To determine whether the HXP system contributes to phosphorus acquisition, we performed genome-wide fitness assays with the *Pv* RB-TnSeq library across 23 phosphorus sources, including inorganic phosphorus sources, the hexose phosphates tested previously as carbon sources, nucleotide phosphorus sources, and macromolecular phosphorus sources. In contrast to their strong fitness defects when hexose phosphates were supplied as carbon sources, HXP genes exhibited no significant fitness defects when these compounds were supplied as phosphorus sources (**Figure 6A**). These results suggest that the HXP system contributes more strongly to carbon utilization than phosphorus acquisition under the tested conditions. This difference may reflect the lower cellular demand for phosphorus relative to carbon, residual phosphorus availability, or compensation by alternative phosphatases and phosphate uptake systems. We did identify mild but significant fitness defects involving *hxpR*, *hxpA*, and the *phoA* homolog (AC8F3B_RS04320) in some phosphorus-source experiments, including the no-added-phosphate control, phosphite, cAMP, and yeast RNA. These phenotypes leave open the possibility that HXP components contribute to phosphorus acquisition under some nutrient-limited conditions.

**Figure 6.**
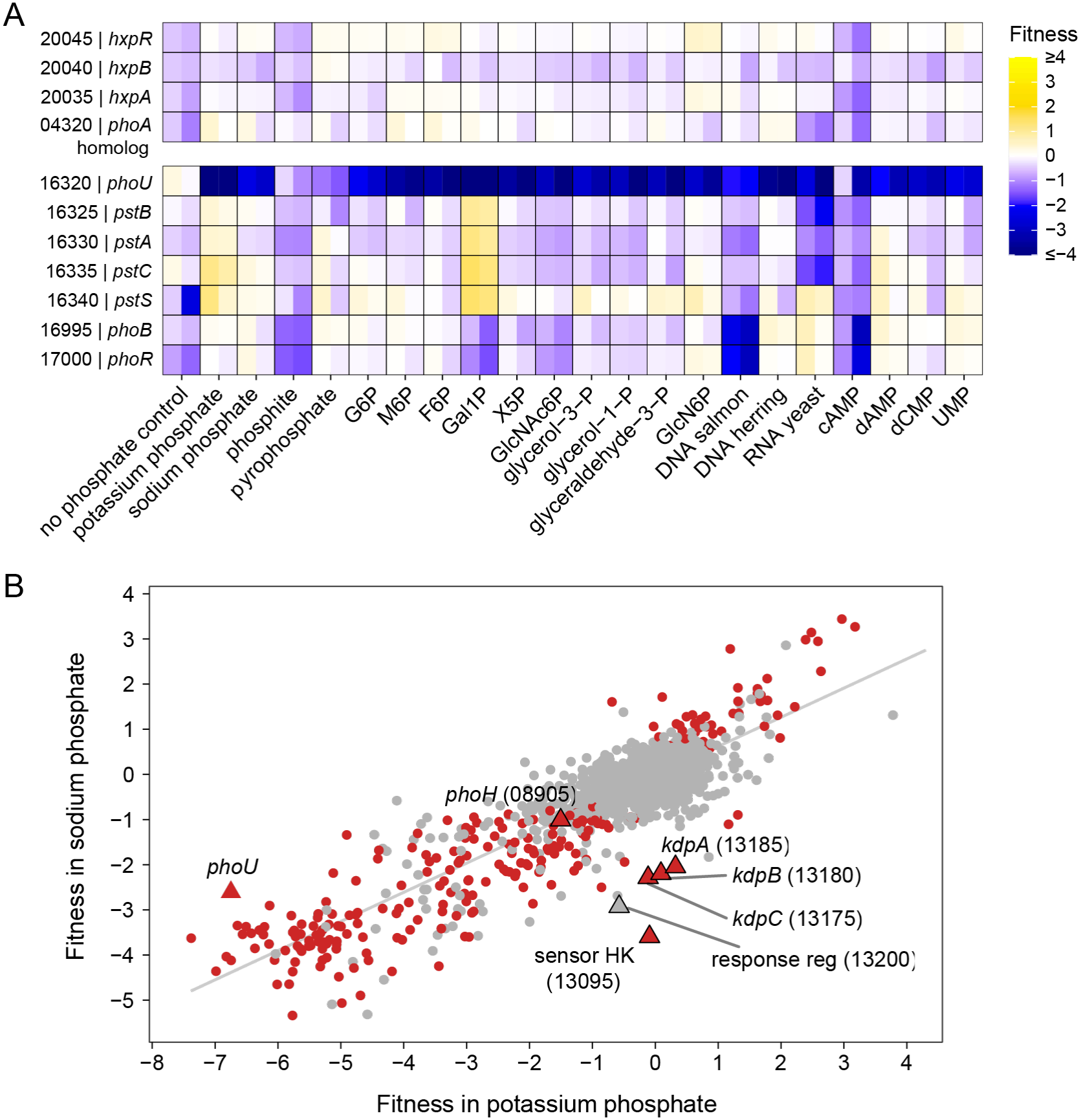
**The HXP system is not required for phosphorus utilization under the conditions tested.** (**A**) Heatmap showing gene fitness values for the HXP cluster and *phoA* homolog (top) and phosphate-associated genes *phoU*, *pstSCAB*, *phoB*, and *phoR* (bottom) across the tested phosphorus sources. Gene labels include abbreviated locus IDs (leaving out the AC8F3B_RS prefix). Data from replicate experiments is plotted separately. (**B**) Scatterplot comparing mean gene fitness values from two replicate experiments in phosphate-limited VB medium supplemented with either 1 mM sodium phosphate or 1 mM potassium phosphate as the phosphorus source. Genes with significant fitness values (|*t*| > 4) are shown in red, whereas genes without significant fitness values are shown in gray. Select genes are labeled and indicated by triangles.

Given that phosphorus metabolism remains relatively unexplored in gut Bacteroidota, we also examined fitness phenotypes of other genes in these assays (**Figure 6A**). Previous work established roles for *phoB*, *phoR*, *phoU*, and *pstSCAB* in phosphate acquisition under phosphate-limited conditions^62,63^, and expression of *phoR*, *phoU*, and *pstSCAB* is reduced in a Δ*phoB B. fragilis* strain. Surprisingly, *phoU* was not important for fitness in the no-added-phosphate control but was important under most other phosphorus-source conditions tested. *phoB* and *phoR* contributed to fitness in the no-added-phosphate control and during growth with phosphite, salmon DNA, and cAMP, whereas *pstSCAB* genes exhibited mild fitness defects under several conditions without clear substrate specificity. Interestingly, a sensor histidine kinase (AC8F3B_RS13095) was important for fitness on sodium phosphate but not potassium phosphate (**Figure 6B**). This histidine kinase may interact with the putative response regulator AC8F3B_RS13200 (**Figure 6B**). Genes exhibiting high cofitness with the histidine kinase included *kdpABC*, which encode a potassium uptake system associated with potassium limitation and osmotic stress. In *B. fragilis*, these genes are strongly upregulated under phosphate-limited conditions in both wild-type and Δ*phoB* strains. Together, these fitness profiles identify genes contributing to growth under different phosphorus-source conditions and suggest potential connections between phosphate acquisition and ion homeostasis in *Pv*.

### The HXP cluster enables targeted enrichment of *P. vulgatus* in a complex synthetic community

Having established that the HXP system is largely restricted to *Pv* and *Pd* and contributes to hexose phosphate utilization, we next asked whether this metabolic capability could be exploited to predictably alter gut microbial community composition. We hypothesized that supplementing a complex gut microbial community with hexose phosphates would selectively enrich species capable of utilizing these compounds, with the HXP cluster providing *Pv* a competitive advantage. To test this hypothesis, we used a 96-member subset of the hCom2 synthetic community^13^, including the type strain *Pv* ATCC8482, which encodes the entire HXP system.

We inoculated the 96-member community into minimal (VB_lowCys) or rich (BHIS_K3) medium supplemented with G6P, F6P, glucose, starch, galactan, mucin, or a mix of all six compounds. In parallel experiments, we added the *Pv* CL09T03C04 RB-TnSeq mutant library to the same community to assess the importance of *hxpRBA* within a community context (**Figure 7A**). We then passaged the communities six times under the same supplementation conditions, collecting cell pellets at each passage for 16S rRNA amplicon sequencing. *Pv* was easily distinguishable from the other 95 community members based on 16S V4. For experiments containing the *Pv* RB-TnSeq library, we also performed BarSeq to measure gene fitness.

**Figure 7.**
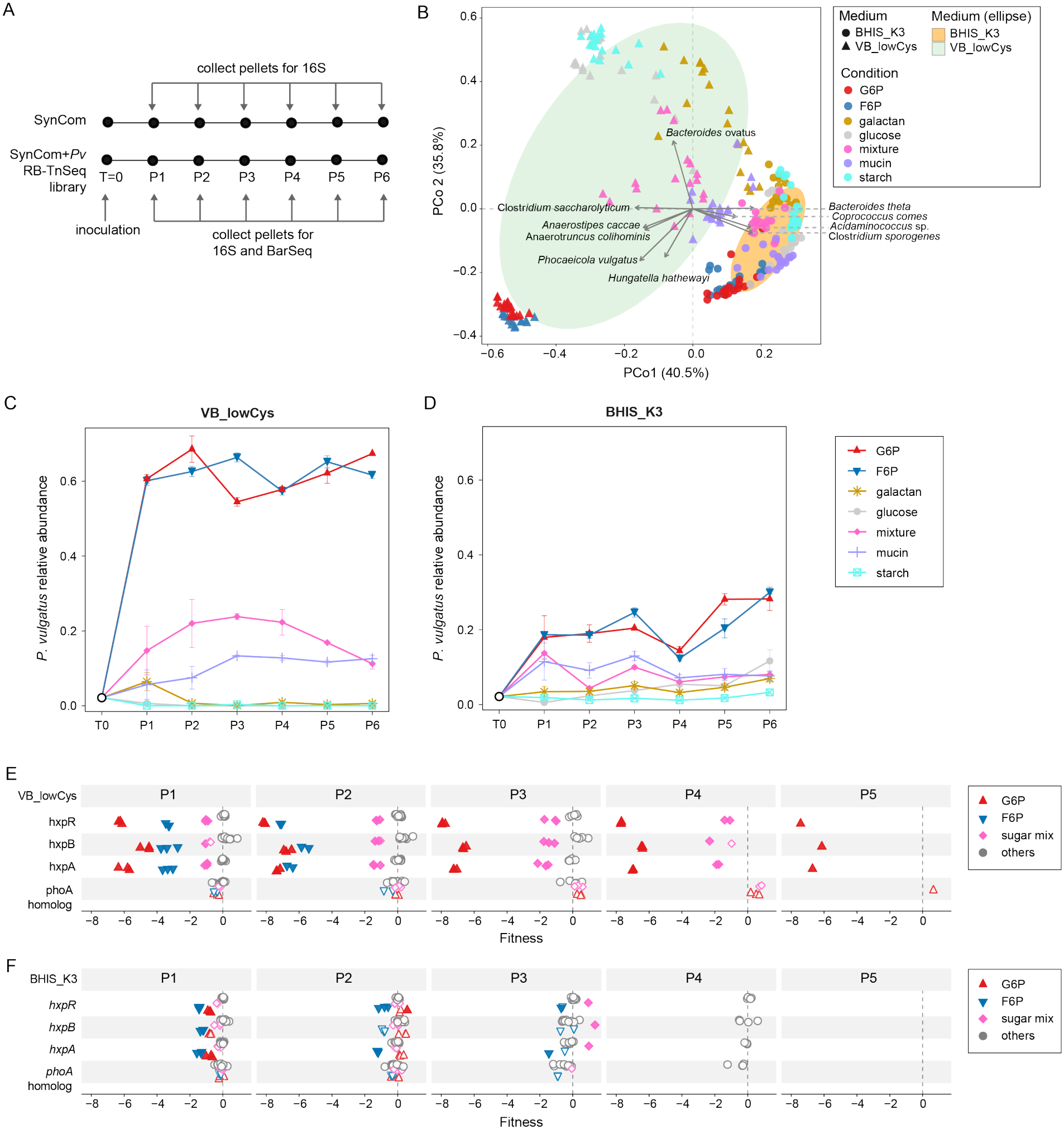
Hexose phosphate supplementation selectively enriches *Pv* in a complex gut community. (**A**) Overview of the experimental design. A 96-member synthetic gut community (SynCom) was cultured alone or supplemented with the *Pv* RB-TnSeq mutant library and serially passaged six times. Community composition was assessed by 16S rRNA amplicon sequencing, and gene fitness was measured by BarSeq in cultures containing the *Pv* mutant library. (**B**) PCoA of Bray-Curtis dissimilarities across two growth media (BHIS_K3 and VB_lowCys), seven substrate supplementation conditions, and six passages, with three replicates per condition (252 samples total). Points represent individual samples, with colors indicating substrate supplementation and shapes indicating growth medium. Ellipses indicate the 1 standard deviation (s.d.) regions for samples grouped by medium. Arrows indicate the direction of increasing relative abundance for the ten taxa most strongly associated with the ordination, with arrow length reflecting the strength of the association as calculated by EnvFit. EnvFit results for all taxa are provided in **Table S5**. (**C-D**) Relative abundance of *Pv* across six passages (P1–P6) in minimal medium (VB_lowCys; **C**) or rich medium (BHIS_K3; **D**) supplemented with the indicated substrates. Points indicate the mean of three replicates, and error bars represent standard deviation **(E-F)** Gene fitness values for the three HXP genes and the *phoA* homolog in the *Pv* RB-TnSeq library during growth with the SynCom in minimal medium (VB_lowCys; **E**) or rich medium (BHIS_K3; **F**). G6P, F6P, and mixed-substrate conditions are highlighted. Only experiments passing the RB-TnSeq quality-control criteria are shown. Points are vertically jittered for visualization. Open symbols indicate fitness values with |*t*|<4, whereas filled symbols indicate values with |*t*|>4.

Principal coordinates analysis (PCoA) of Bray-Curtis dissimilarities revealed clear separation of samples by both medium and supplementation condition (**Figure 7B**). PERMANOVA confirmed that growth medium and added carbon source were the dominant drivers of variation in community composition, explaining 29.8% and 37.4% of the total variance, respectively (medium: *R*^2^ = 0.298, *p* = 0.001; condition: *R*^2^ = 0.374, *p* < 0.001), whereas passage number explained relatively little variation (*R*^2^ = 0.035, *p* < 0.001). Community composition changed relatively little after the first passage (P1) (**Figure S8**). EnvFit analysis showed that *Pv* had the strongest association with the ordination among community members (*R*^2^ = 0.96), with its vector pointing toward samples supplemented with G6P or F6P (**Figure 7B**; **Table S5**). The *Hungatella hathewayi* vector also pointed toward hexose phosphate-supplemented samples, suggesting that this species may benefit directly or indirectly from these conditions.

Next, we examined the relative abundance of each species across media and supplementation conditions. A total of 57 species were detected above 0.1% relative abundance (**Figure S8**) representing ∼75% of the species that were detected at *T =* 0. *Pv* was strongly enriched following supplementation with G6P or F6P, reaching 67.4% and 61.7% relative abundance, respectively, by the sixth passage in minimal medium (**Figure 7C**). This represented a substantial increase relative to the other supplementation conditions. *Pv* also reached relatively high abundance when the mixture of six compounds was added, suggesting that hexose phosphates provide a competitive advantage even when other substrates are available. Although the effect was less pronounced, hexose phosphate supplementation also enriched *Pv* in rich medium, where it reached 28% and 30% relative abundance with G6P and F6P, respectively, by the sixth passage (**Figure 7D**). These results demonstrate that hexose phosphate supplementation can selectively enrich *Pv* within a complex synthetic gut community across distinct nutrient environments.

Finally, we asked whether the HXP cluster contributes to *Pv* fitness within a microbial community. Analysis of the RB-TnSeq data revealed strong fitness defects for all three HXP genes in minimal medium supplemented with G6P or F6P, whereas the PhoA homolog implicated in Gal1P metabolism did not exhibit a significant fitness defect (**Figure 7E**). Interestingly, the HXP cluster also exhibited mild but significant fitness defects in the mixed-substrate condition, in which hexose phosphates were present at lower concentrations. This result suggests that HXP provides a competitive advantage even when other carbon sources are available. In rich medium, the HXP genes exhibited weaker fitness defects during the earlier passages with hexose phosphate supplementation (**Figure 7F**). We speculate that these weaker phenotypes reflect the greater availability of alternative substrates in rich medium. Consistent with this interpretation, we did not detect significant negative fitness effects for the HXP genes in the mixed-substrate condition in rich medium. Together, these experiments demonstrate that hexose phosphate supplementation selectively enriches *Pv* in a complex gut community and that the HXP cluster provides a competitive advantage under these conditions.

## Discussion

In this study, we identified a previously uncharacterized hexose phosphate utilization system in gut *Phocaeicola* species, which we term the hexose phosphate (HXP) utilization system. Our working model is that HxpA functions as an outer membrane porin that transports hexose phosphates into the periplasm, HxpR acts as an inner membrane sensor that may regulate expression of the HXP cluster, and HxpB functions as a periplasmic phosphatase that releases the phosphate for subsequent transport into the cytoplasm. Further mechanistic work will be required to characterize the HXP system, particularly the putative regulatory role of the atypical HxpR protein and the substrate specificity of the multiple phosphatases encoded by these bacteria. The HXP system appears mechanistically distinct from the well-characterized hexose monophosphate acquisition system UhpABCT^53–56^, in which G6P enters the periplasm through a nonspecific porin and is subsequently transported intact into the cytoplasm. It also differs from the ATP-dependent binding protein-dependent transporter system AfuABC^56^, described in Gammaproteobacteria including *Escherichia coli*, *Salmonella* Typhimurium*, and Actinobacillus pleuropneumoniae*, which also transports G6P intact into the cytoplasm. In contrast, the HXP system is predicted to employ a dedicated outer membrane porin and periplasmic dephosphorylation before sugar uptake. To our knowledge, this is the first reported hexose phosphate acquisition system in a commensal gut Bacteroidota species, whereas most previous studies have focused on systems in the Enterobacterales, which are generally associated with disease^56^.

If extracellular hexose monophosphates are physiologically relevant nutrients in the gut, where do they originate? Dietary sugar phosphates may contribute relatively little to the colonic pool because intestinal alkaline phosphatases have broad substrate specificity and could dephosphorylate these compounds before the reach the colon^64^. Other potential sources include microbial and host cells. Our fitness experiments demonstrated that *Pv* relies more strongly on pathways associated with host-derived mucin glycans under the polysaccharide-deficient diet, illustrating how host-derived nutrients may contribute to its fitness in the gut. Bacterial cells also maintain substantial intracellular pools of hexose phosphates. For example, G6P reaches 7.9 mM and fructose-1,6-bisphosphate reaches 15 mM in exponentially growing *E. coli*, with similar intracellular metabolite pools reported in yeast and mammalian cells^23,24^. Given that bacterial densities in the human colon can reach ∼10^11^ cells/mL^65^, and that bacterial turnover occurs through processes including autolysis, phage predation, and immune-mediated killing, cell lysis could provide a source of extracellular sugar phosphates. Turnover of exfoliated epithelial cells could provide an additional source. However, intracellular metabolite concentrations do not establish extracellular availability, which will depend on the rates of release, degradation, and consumption. Further characterization of the sources and fluxes of extracellular sugar phosphates will therefore be necessary to establish their physiological importance for the HXP system.

Evidence that sugar phosphates are present in intestinal samples provides some support for their potential availability in the gut. G6P, M6P, F6P, and sedoheptulose-7-phosphate (S7P) have been detected by untargeted liquid chromatography–mass spectrometry (LC-MS) metabolomics in mice cecal samples^66^. Untargeted LC-MS studies of human feces have yielded mixed results, with G6P detected in some studies but not others^67,68^. These highly polar metabolites can be difficult to detect using conventional chromatographic methods, although hydrophilic interaction liquid chromatography (HILIC) with negative-ion detection can improve their separation. Moreover, untargeted metabolomics studies often lack authentic chemical standards and calibration curves, limiting absolute quantification. More direct evidence comes from a targeted LC-MS/MS study using an optimized method for separating sugar phosphates, which detected G6P, M6P, F6P, and S7P in mouse luminal contents, stool pellets, and mucus scrapings at micromolar concentrations^56^. These findings establish that hexose phosphates can be detected in the intestinal environment, although their extracellular concentrations and accessibility to gut bacteria like *Pv* remain uncertain.

A recent study examining *Pv* colonization factors in healthy and dysbiotic (colitis) mouse models using RB-TnSeq did not identify significant fitness defects associated with HXP genes^20^, consistent with our own mouse experiments. The absence of a detectable phenotype could reflect the availability of alternative carbon sources, particularly because the previous experiments involved mono-associated germ-free mice. However, the contribution of HXP to fitness *in* vivo may also depend on the availability of extracellular hexose phosphates and the presence of competing microorganisms. A similar distinction between colonization and competitive fitness has been reported for *Citrobacter rodentium,* in which deletion of the sugar phosphate acquisition gene *afuA* did not significantly affect bacterial burdens during individual infections^56^. However, competitive infection experiments revealed that the Δ*afuA* mutatnt was impaired relative to wild-type in both colonic tissue and feces. These observations suggest that the contribution of sugar phosphate utilization to fitness may be more apparent under competitive conditions.

The high prevalence of the HXP cluster in *Pv* and *P. dorei*, together with its rarity among other gut Bacteroidota, including prominent species such as *Bt*, *B. fragilis*, and *B. ovatus*^3,17,69^, identifies hexose phosphates as a potential substrate class for selective enrichment within gut microbial communities. Our demonstration that the HXP cluster confers a competitive advantage to *Pv* in a complex synthetic community, together with its ability to transfer hexose phosphate utilization to *Bt*, suggests that this metabolic capability could be exploited for microbiome manipulation. Unlike complex polysaccharides such as porphyran, which can reach the colon largely intact and selectively support bacteria possessing specialized degradation pathways^25^, hexose phosphates may be susceptible to dephosphorylation by host and microbial phosphatases during intestinal transit^64^. Although this susceptibility could limit their utility for targeting colonic communities, it also raises the possibility of spatially restricted supplementation. If phosphorylated sugars remain available long enough to support bacterial growth before being dephosphorylated, they could provide a transient selective advantage to organisms possessing the HXP system in the small intestine. Thus, differences in substrate stability along the gastrointestinal tract may offer another dimension for designing targeted microbiome interventions.

## Materials and Methods

### Bacterial strains, compounds, and growth conditions

*P. vulgatus* CL09T03C04 (HM-720) and *P. dorei* CL03T12C01 (HM-718) were obtained from BEI Resources (NIAID, NIH) as part of the Human Microbiome Project. *Pv* and *Pd* were grown at 37°C in an anaerobic chamber (Coy) supplied with a gas mixture of 10% hydrogen, 5% carbon dioxide, and 85% nitrogen. The chamber atmosphere was maintained at 2.5-3.5% hydrogen, with oxygen readings of 0 ppm. A complete list of strains used in this study is provided in **Table S6**. Compounds were primarily purchased from Sigma-Aldrich, and many were previously used in studies from our group^3,29^ (**Table S1**). Strains were routinely grown in Brain Heart Infusion (BHI) medium supplemented with 1.0 g/L L-cysteine, 5 mg/L hemin, and 1 mg/L menadione (BHIS_K3), or plated on BHIS_K3 agar plates containing 1.5% agar (**Table S7**). RB-TnSeq fitness assays and RNA-Seq experiments were performed in Varel-Bryant Medium^3,70^ containing either 8.25 mM L-cysteine (VB) or 3 mM L-cysteine (VB_lowCys). The lower-cysteine formulation was used because elevated cysteine concentrations can inhibit the growth of some gut bacteria in minimal medium^19^. Media and plates were pre-reduced in the anaerobic chamber for at least 16 hours before use.

### Genome sequencing

For this study, we generated an updated genome assembly of *P. vulgatus* CL09T03C04. Cell biomass from the wild-type strain was sent to Plasmidsaurus for short-read Illumina and long-read Nanopore sequencing. The genome was assembled using Flye v. 2.9.6+^71^. The resulting assembly consists of two contigs and is available in NCBI RefSeq (GCF_061572675.1). All *Pv* RB-TnSeq and RNA-Seq analyses were performed using this updated genome assembly. For *Pd* CL03T12C01, we used the publicly available complete genome assembly (NCBI RefSeq GCF_001640865.1).

### RB-TnSeq library construction in *Pv* and *Pd*

The *Pv* CL09T03C04 RB-TnSeq library used in this study was described previously^19^. The *P. dorei* CL03T12C01 library was generated using a method similar to that described previously for *Bt* VPI-5482^3^. Briefly, wild-type *P. dorei* CL03T12C01 was conjugated with an *E. coli* donor strain (AMD776) carrying the barcoded transposon delivery vector pTGG46_NN1. Transposon mutants were selected on BHIS_K3 agar plates supplemented with 5 µg/mL erythromycin and 100 µg/mL gentamicin. Approximately 100,000 mutants were pooled and grown in BHIS_K3 supplemented with 5 µg/mL erythromycin and 100 µg/mL gentamicin, after which multiple single-use glycerol stocks of the library were prepared. Cell biomass was also collected, genomic DNA was extracted using the DNeasy Blood & Tissue Kit (Qiagen), and transposon insertion junctions were selectively amplified using a two-step PCR protocol^72^. The amplified junctions were sequenced on an Illumina NovaSeq platform, allowing 98,520 uniquely barcoded mutants to be mapped to genomic insertion sites using the previously described TnSeq analysis pipeline^28^.

### *In vitro* RB-TnSeq genome-wide fitness assays

Genome-wide mutant fitness assays were conducted as described previously^3,28,29,73^. For both *Pv* and *Pd*, a 2 mL glycerol stock of the full transposon mutant library was thawed and inoculated into 40 mL of BHIS_K3 supplemented with 5 µg/mL erythromycin. Cultures were grown for 16 h to early saturation phase, reaching an OD_600_ of ∼2-2.7. Six 1.2 mL cell pellets were collected as reference Time0 samples, and the remaining cells were used for fitness assays. Cells were washed twice with the corresponding VB medium lacking carbon for carbon-source experiments or phosphate for phosphorus-source experiments. Fitness assays were performed in 96-well deep-well plates (Costar) or 24-well plates (Greiner), with a starting OD of 0.02 and a final culture volume of 1.2 mL. Carbon-source experiments were performed in VB or VB_lowCys medium with the indicated carbon sources, generally at concentrations of 10–20 mM. Phosphorus-source experiments were performed in glucose-containing VB medium lacking added phosphate, supplemented with 1 mM of the indicated phosphorus source (**Table S7**). Cultures were grown to stationary phase, after which cell pellets were collected. Genomic DNA was extracted from Time0 and experimental samples in a 96-well format using the QIAamp 96 DNA Qiacube HT Kit (Qiagen). Barcode sequencing (BarSeq) was performed as described previously^28^, except that dual-indexed primers were used to minimize index hopping, with sequencing performed on an Illumina NovaSeq instrument. Strain and gene fitness values, together with their associated t-scores, were calculated as described previously^28,29^. Significant gene fitness phenotypes were defined as |fitness| ≥ 1 and |t-score| ≥ 4 in at least half of the replicate experiments for each condition.

### Mouse experiments with the *Pv* RB-TnSeq library

Eight to nine-week-old female germ-free Swiss Webster mice were housed in sterile isolator cages under a 12-h light/dark cycle. All animal procedures were approved by the Stanford University Institutional Animal Care and Use Committee and conducted in accordance with institutional guidelines. Mice were fed either a standard diet (SD; LabDiet 5K67) or a MAC-deficient diet (MD; modified TD.150689, Envigo), which was deficient in microbiota-accessible carbohydrates and enriched in simple sugars (four mice per group). The switch to MD took place at the same time as RB-TnSeq library inoculation. The MD contained <1% dietary fiber, whereas the SD contained ∼15% complex polysaccharides. All mice were orally gavaged with 200 µL of the barcoded *Pv* CL09T03C04 transposon insertion library containing ∼10^8^ CFU. Fecal pellets were collected daily for seven days and immediately frozen at –20°C or –80°C. Genomic DNA was extracted from whole fecal pellets using the PowerSoil-htp Kit (Qiagen) as described previously^74^. Extracted DNA was subsequently processed for BarSeq and fitness analysis using the same procedures as the *in vitro* experiments.

### RNA-Seq experiments and analysis

*Pv* CL09T03C04 was inoculated into 4 mL of VB containing 20 mM D-glucose and grown to saturation (OD_600_ ∼0.9). Cells were washed twice with VB medium lacking carbon and transferred into 4 mL of VB containing either 20 mM D-glucose or 20 mM G6P, with two replicates per condition, at a starting OD_600_ of 0.04. When cultures reached mid-log phase (OD_600_ = 0.4–0.6), approximately 2 mL of culture were harvested, and total RNA was extracted using the RNeasy Mini Kit (Qiagen) according to the manufacturer’s protocol. RNA purity was assessed using a NanoDrop spectrophotometer (A_260_/A_280_ ≥ 2.0 and A_260_/A_230_ ≥ 2.0), and RNA integrity was assessed by gel electrophoresis. RNA samples were submitted to Novogene (Sacramento, CA, USA) for quality control, library preparation, and sequencing. Ribosomal RNA was depleted from total RNA^19^, followed by ethanol precipitation. Fragmented RNA was reverse-transcribed using random hexamer primers, and strand-specific (directional) libraries were constructed using the dUTP method. Libraries were then subjected to end repair, A-tailing, adapter ligation, size selection, amplification, and purification. Libraries were sequenced on an Illumina NovaSeq 6000 platform, generating paired-end 150-bp reads. Sequencing yielded 8.75–10.3 million read pairs per sample, with more than 95% of bases having Phred quality scores ≥30.

Raw RNA-Seq reads were assessed before and after trimming using FastQC (v0.12.1)^75^. Adapter sequences and low-quality reads were removed using Trimmomatic (v0.39)^76^ in paired-end mode with the following parameters: ILLUMINACLIP:TruSeq-polyG-PE.fa:2:30:10:8:TRUE; LEADING:5; TRAILING:5; SLIDINGWINDOW:4:15; MINLEN:40.

The reference transcriptome for *Pv* CL09T03C04 was obtained from NCBI, and a kallisto index was constructed from the transcript sequences. Transcript abundance was quantified by pseudoalignment using kallisto^77^ in paired-end quantification mode with default parameters. Differential gene expression analysis was performed in R using DESeq2 (v1.42.1)^78^. Counts were normalized using DESeq2’s median-of-ratios size factors, and differential expression between glucose- and G6P-grown cultures was tested for each gene using the Wald test on a negative-binomial generalized linear model. *p*-values were adjusted for multiple hypothesis testing using the Benjamini-Hochberg procedure. Genes with |log_2_(fold change)| ≥ 1.5 and an adjusted *p* < 0.05 were considered differentially expressed.

### Plasmid construction

The oligonucleotides used for plasmid construction are listed in **Table S8**, and all plasmids used in this study are described in **Table S9**. To generate CRISPR vectors for targeted gene deletions, the pFW6000 backbone vector^59^ (AddGene #224215) was linearized with BamHI (NEB) and assembled by Gibson Assembly (NEB) with the constitutive *rpoD* promoter from *Bt* with a CRISPR array, and upstream and downstream homology arms. pFW6000 contains an anhydrotetracycline (aTc)-inducible FnCpf1 under the control of the P1TDP promoter. For deletion of the entire HXP cluster, a single guide RNA (sgRNA) targeting the first gene in the operon (*hxpR*) was designed, together with 1-kb homology arms flanking the HXP cluster. For individual gene deletions, sgRNAs targeting the genes of interest were designed with 1-kb homology arms flanking each gene. Integrative vectors were constructed by three-fragment Gibson assembly using pNBU2-ermG^60^ linearized by PCR with specific primers (**Table S8**), the *rpoD* promoter from *Bt,* and the gene(s) of interest. Gibson assembly was performed according to the manufacturer’s instructions (NEB). *E. coli* 10-beta (NEB) cells were used to propagate the constructs. Three colonies from each cloning reaction were selected and grown, plasmid was extracted using a Monarch Kit (NEB), and whole-plasmid sequencing was performed by Elim Biopharmaceuticals (Hayward, CA). A clone with the correct DNA sequence was selected for downstream experiments. Additional information about plasmid construction is provided in **Table S9**.

### Targeted gene deletions

Targeted gene deletions in *Pv* were generated using the CRISPR-FnCpf1 system, as described previously with some modifications^59,79^. CRISPR vectors were electroporated into an *E. coli* WM3064 donor strain. Conjugation was performed by mixing 1 OD_600_ equivalent of *Pv* cells from an overnight culture grown in BHIS_K3 with 1 OD_600_ equivalent of WM3064 donor cells grown to mid-log phase (OD_600_ = 0.6–0.8) in LB supplemented with 50 µg/mL carbenicillin and 300 µM diaminopimelic acid (DAP). Donor cells were washed three times to remove antibiotics before conjugation. Conjugation was carried out for 16–20 h on BHIS_K3 plates supplemented with 300 µM DAP. Cells were then scraped into 4 mL of BHIS_K3 containing 15% glycerol and frozen in multiple aliquots. A 500 µL aliquot of the conjugation mixture was inoculated into 40 mL of BHIS_K3 supplemented with 10 µg/mL erythromycin and 100 µg/mL gentamicin for counterselection against *E. coli*, and grown anaerobically at 37°C for two days. The culture was then serially diluted and plated on BHIS_K3 agar containing 10 µg/mL erythromycin and 100 ng/mL aTc to induce for FnCpf1 expression. Six to eight colonies were selected and passaged without antibiotics three times to cure the CRISPR plasmid. Candidate mutants were screened for the intended deletion by PCR using primers located outside the homology arms. One correctly deleted clone was selected for subsequent functional assays.

### Genome integration using pNBU2

Complementation and heterologous expression constructs were delivered using the pNBU2-derived integrative system^60^ (Addgene #90324). The entire HXP cluster or individual genes were cloned into the pNBU2 backbone under the control of the *Bt rpoD* promoter using Gibson assembly. Vectors were electroporated into an *E. coli* WM3064 donor strain, and conjugation was performed as described above for targeted gene deletions using the CRISPR system. The conjugation mixture was plated directly onto BHIS_K3 agar supplemented with 10 µg/mL erythromycin and 100 µg/mL gentamicin for selection. Six to eight colonies were selected and passaged twice to cure the plasmid. Chromosomal integration was assessed by PCR using attachment-site-specific primers, and one PCR-verified clone was selected for downstream analysis.

### Protein homology and synteny analysis across Bacteroidales and other prokaryotes

Homologs of the three HXP proteins from *Pv* CL09T03C04 were searched across Bacteroidales using the fast.genomics database^61^ with default search parameters. At the time of analysis, the database contained 1,884 high-quality Bacteroidales genomes representing 651 species across 138 genera and 45 families, with 1–10 representative strains per species. Homologs were defined by ≥30% amino acid identity, ≥50% query coverage, and an E-value ≤ 1 × 10^-3^. A broader taxonomic search queried HxpR (AC8F3B_RS20045), the first gene in the HXP cluster, against 7,312 representative genomes spanning bacterial and archaeal genera. Gene neighborhood conservation (synteny) was assessed visually from fast.genomics output.

### Prevalence of HXP protein homologs within species

To determine the within-species prevalence of the *hxpRBA* genes, we developed a custom protein presence-absence survey pipeline. For each target species, strains were identified using species assignments from GTDB release 220^80^, which uses ∼95% average nucleotide identity (ANI) to delineate species. Proteome FASTA files for all GTDB-classified strains with RefSeq assemblies were downloaded from NCBI using the Datasets CLI (v18.32)^81^. Protein homology was assessed using DIAMOND BLASTP (v2.2.2)^82^ with default sensitivity settings. A query protein was considered present in a genome if the best hit met all of the following thresholds: ≥30% amino acid identity, ≥50% query coverage, and E-value ≤ 1 × 10^-3^. The pipeline and analysis code are available on Github (https://github.com/suryatri1/protein-search).

### Community experiments with a 96-member SynCom

A reduced 96-member version of the hCom2 defined community^13^ was used as a complex synthetic community (SynCom) to test whether HXP-mediated hexose phosphate utilization confers a fitness advantage on *Pv*. The community included *Pv* ATCC 8482. All experiments were conducted in an anaerobic chamber (Coy), with media pre-reduced for 16-24 h and cultures grown at 37°C. Identical 96-well deep-well plates (Nunc, 2 mL) were prepared in triplicate with 2X stocks of carbon substrates at the following final concentration: 10 mM D-glucose, 10 mM G6P, 10 mM F6P, 5 g/L galactan, 5 g/L soluble starch, 5 g/L mucin type III. The sugar mixture contained 1.43 mM D-glucose, 1.43 mM G6P, 1.43 mM F6P, 0.72 g/L galactan, 0.72 g/L soluble starch, 0.72 g/L mucin III, and 0.72 g/L arabinan. Plates were sealed in Mylar bags and stored at –80°C. Pre-aliquoted substrate plates were thawed anaerobically for 16-24 h before inoculation.

For community experiments without the *Pv* RB-TnSeq library, a glycerol stock of the assembled SynCom was thawed and inoculated at a 1:200 dilution into 1.2 mL of medium (VB_lowCys or BHIS_K3_noGlucose) containing the indicated carbon substrates. Cultures were incubated anaerobically at 37°C in an atmosphere of 5% hydrogen, 10% carbon dioxide, and 85% nitrogen. For parallel experiments containing the *Pv* RB-TnSeq library, an early-stationary-phase overnight culture of the *Pv* transposon mutant library was added to the SynCom at Time0 to a starting OD_600_ of 0.01, measured using a QuickDrop Spectrophotometer (Molecular Devices). Six cell pellets from the mutant library were collected as Time0 reference samples for BarSeq. Cultures were serially passaged six times (P1–P6) at 48-h intervals, using a 1:200 dilution into 1.2 mL of fresh medium of the same composition using a RAININ MicroPro 300. At each passage, samples were centrifuged using an Eppendorf 5920R (15 min, 3,428*g*, 4°C), supernatants were removed, and cell pellets were stored at –80°C until DNA extraction. DNA extraction and BarSeq was performed as described previously^3,28,72^.

### 16S rRNA sequencing analysis of synthetic communities

Principal coordinates analysis (PCoA) was performed on 16S rRNA amplicon sequencing data from synthetic-community samples with and without the *Pv* RB-TnSeq mutant library. Counts were converted to relative abundances by dividing each taxon’s read count by the total read count within each sample. Samples were subset according to the experimental conditions of interest, including growth medium, carbon source, and passage number. Pairwise community dissimilarities were calculated using the Bray-Curtis index on the relative abundance matrix with the vegdist function in the R package vegan. PCoA was performed on the resulting dissimilarity matrix using the pcoa function in the R package ape. Differences in community composition were tested using permutational multivariate analysis of variance (PERMANOVA) with the adonis2 function in vegan, using 999 permutations. EnvFit analysis was performed using the envfit function in vegan to identify taxa whose relative abundances were associated with the ordination. Relative abundance bar plots display the 57 species that reached a relative abundance of at least 0.1% in at least one sample.

## Data availability

RNA-Seq data for wild-type *Pv* CL09T03C04 grown in defined medium containing either glucose or G6P are available in the NCBI sequence read archive (SRA) under BioProject accession PRJNA1526316. RB-TnSeq gene fitness data are available through the Fitness Browser (https://fit.genomics.lbl.gov/cgi-bin/myFrontPage.cgi).

## Acknowledgements

We thank Ophelia Venturelli for providing the CRISPR vector for gene deletions, Yolanda Huang for providing the pNBU2-ErmG plasmid for gene integrations, and Dmitry Rodionov for discussions and input on GalNAc. This work was funded by NIH grant RM1 GM135102 (to J.L.S, K.C.H., A.M.D.). J.L.S. and K.C.H. are Biohub Investigators.

