## Supplemental Figures for "A hexose phosphate utilization cluster enables targeted enrichment of *Phocaeicola vulgatus* in gut microbial communities"

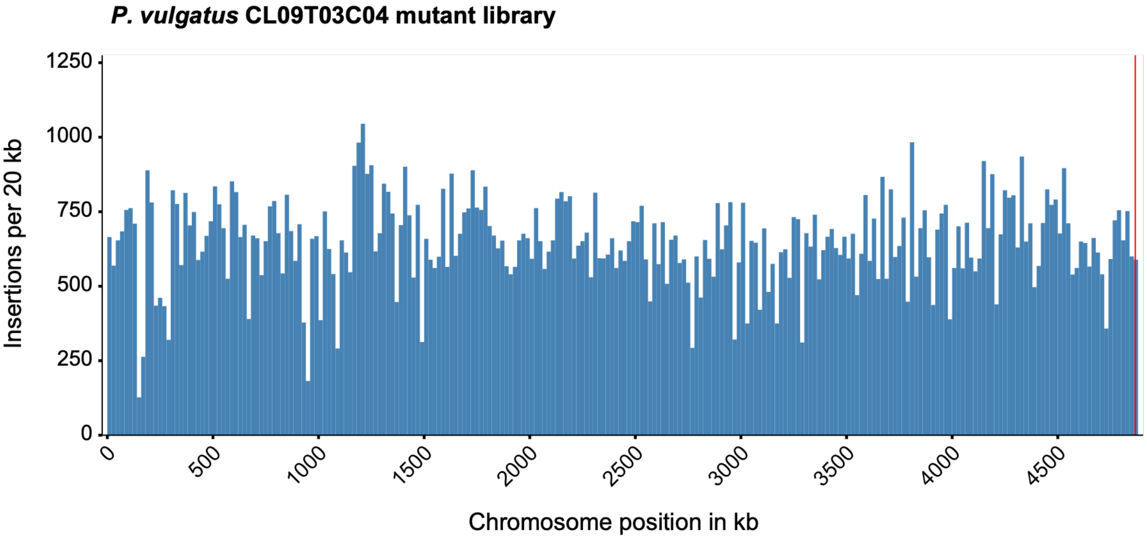


**Figure S1. Genome-wide coverage of the *P. vulgatus* RB-TnSeq library.** Number of transposon insertions per 20-kb interval across the genome of *Pv* CL09T03C04 library. The red vertical line indicates the boundary between the two contigs in the genome assembly.

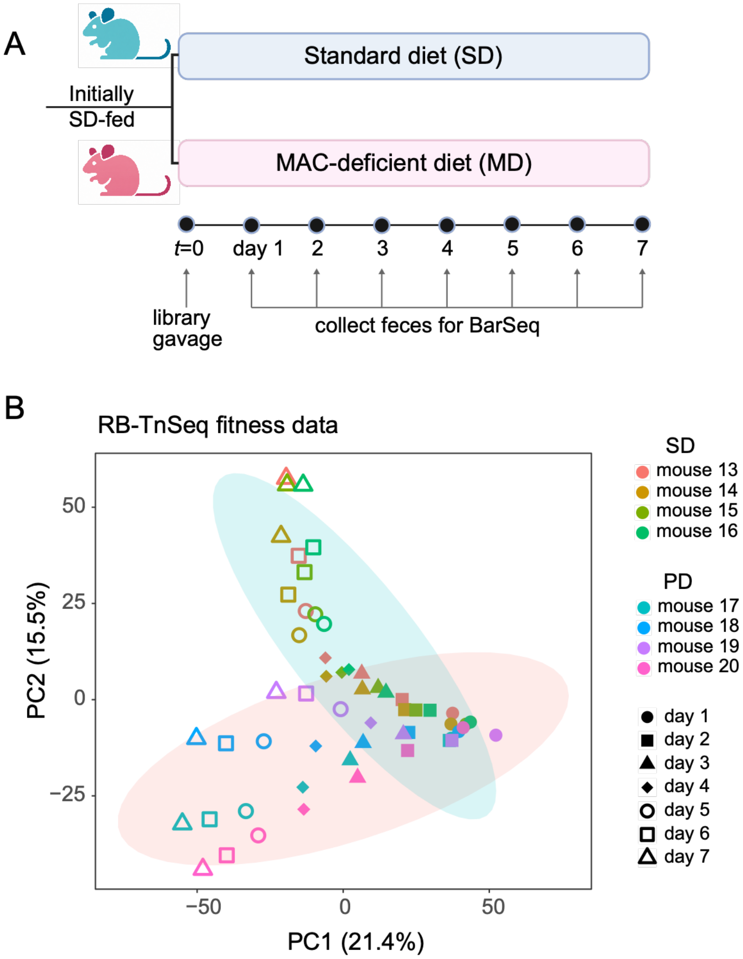


**Figure S2. RB-TnSeq fitness experiments in mice fed a standard diet (SD) or MAC-Deficient Diet (MD).** (**A**) Experimental design. Germ-free mice fed SD were gavaged with the *Pv* RB-TnSeq mutant library on day 0. Half of the mice were also switched to MD on day 0. Fecal pellets were collected daily for seven days for DNA extraction and BarSeq analysis. (**B**) Principal coordinates analysis (PCoA) of *Pv* RB-TnSeq gene fitness profiles, with each point representing one mouse at one sampling day. Colors indicate individual mice, and shapes indicate sampling days. Shaded regions represent 95% confidence ellipses grouped by diet. Axes indicate the percentage of variation represented by each principal component. Mice 13-16 received SD, and mice 17-20 received MD.

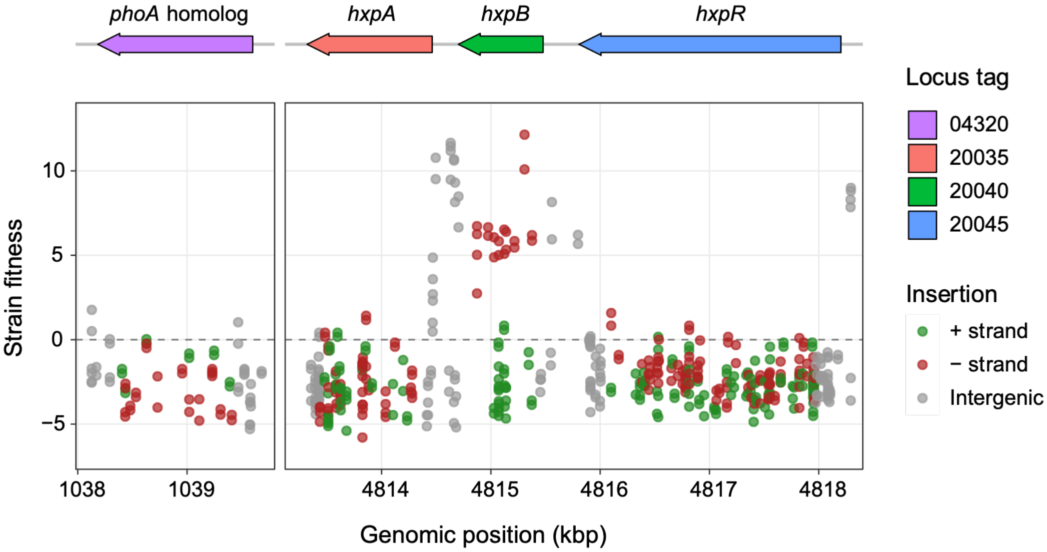


**Figure S3. Strain-level fitness scores during growth on galactose-1-phosphate (Gal1P).** Fitness scores of individual transposon insertion mutants within and surrounding the *hxpRBA* cluster and a *phoA* homolog in *Pv*. Data from two independent Gal1P fitness experiments are shown. Transposon insertions within the central 10-90% of each protein-coding gene, which were used to calculate gene-level fitness scores, are shown in green (positive-strand insertions) or red (negative-strand insertions). Gray points represent insertions outside this region or in intergenic regions.

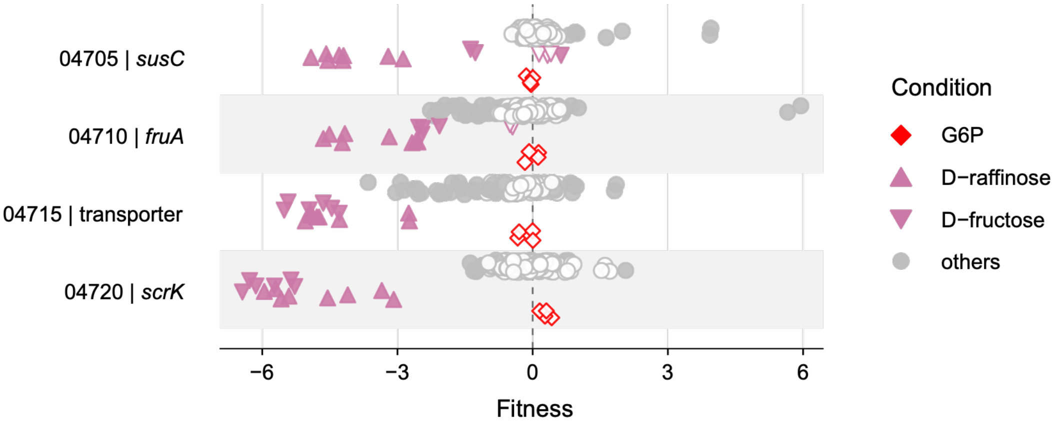


**Figure S4. G6P-induced genes are dispensable for growth on G6P but contribute to fructose and raffinose utilization.** Fitness scores for four genes in a predicted operon that were upregulated during growth on G6P but not important for fitness on G6P. The operon contains genes annotated as *susA*, *fruA*, a putative transporter, and *scrK*. Fitness scores shown for growth on G6P, raffinose, fructose, and other carbon source conditions tested in this study. Filled symbols indicate significant fitness scores ($|t| > 4$). Vertical positions are randomly jittered for visualization.

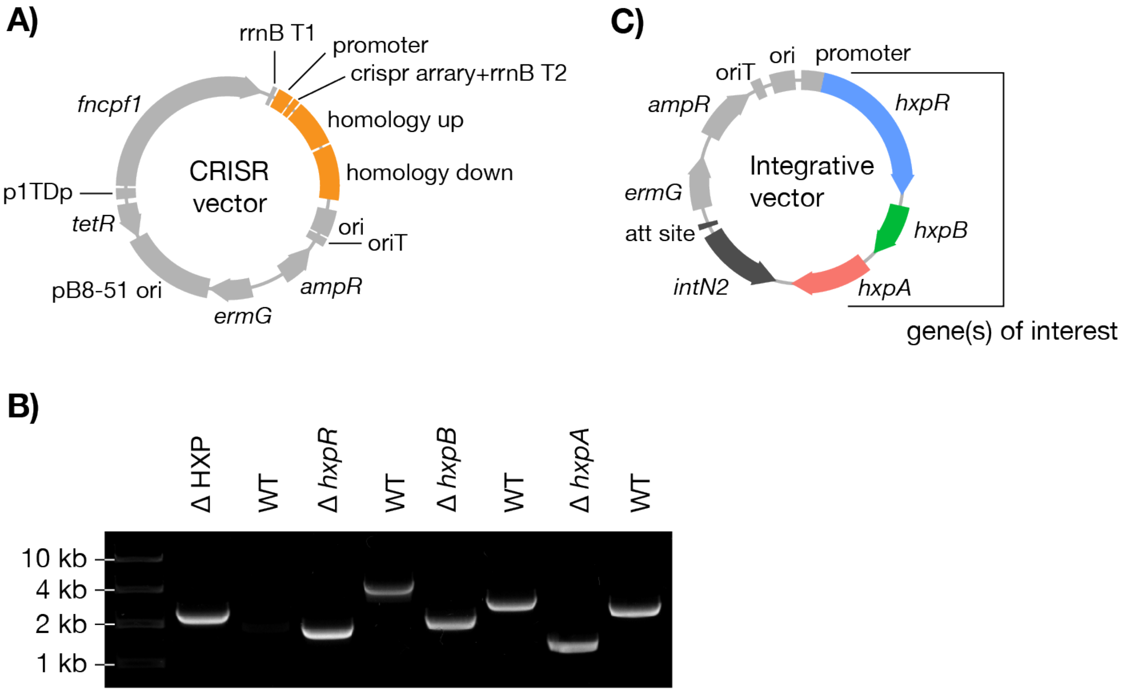


**Figure S5. Plasmid maps and PCR validation of gene deletion strains**. (**A**) Plasmid map of the CRISPR vector used for targeted gene deletions, adapted from Feng *et al*[1]. The vector backbone is shown in gray, and the CRISPR array, promoter, and homology arms are shown in orange. (**B**) PCR validation of gene deletions. Primers annealing outside of the targeted gene or gene cluster were used to confirm deletions, with PCR products shown for each mutant and the wild-type (WT) strain. (**C**) Plasmid map of the pNBU2-derived integrative vector[2]. Genes of interest (light blue, green, and peach) were cloned into the vector backbone using Gibson assembly.

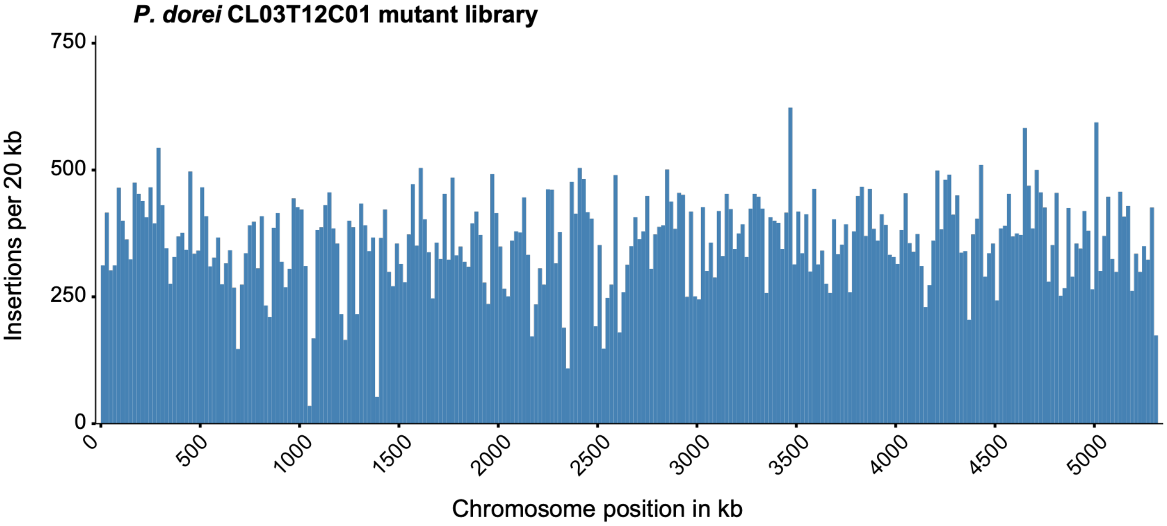


**Figure S6. Genome-wide coverage of the *P. dorei* RB-TnSeq library.** Number of transposon insertions per 20-kb interval across the chromosome of *P. dorei* CL03T12C01.

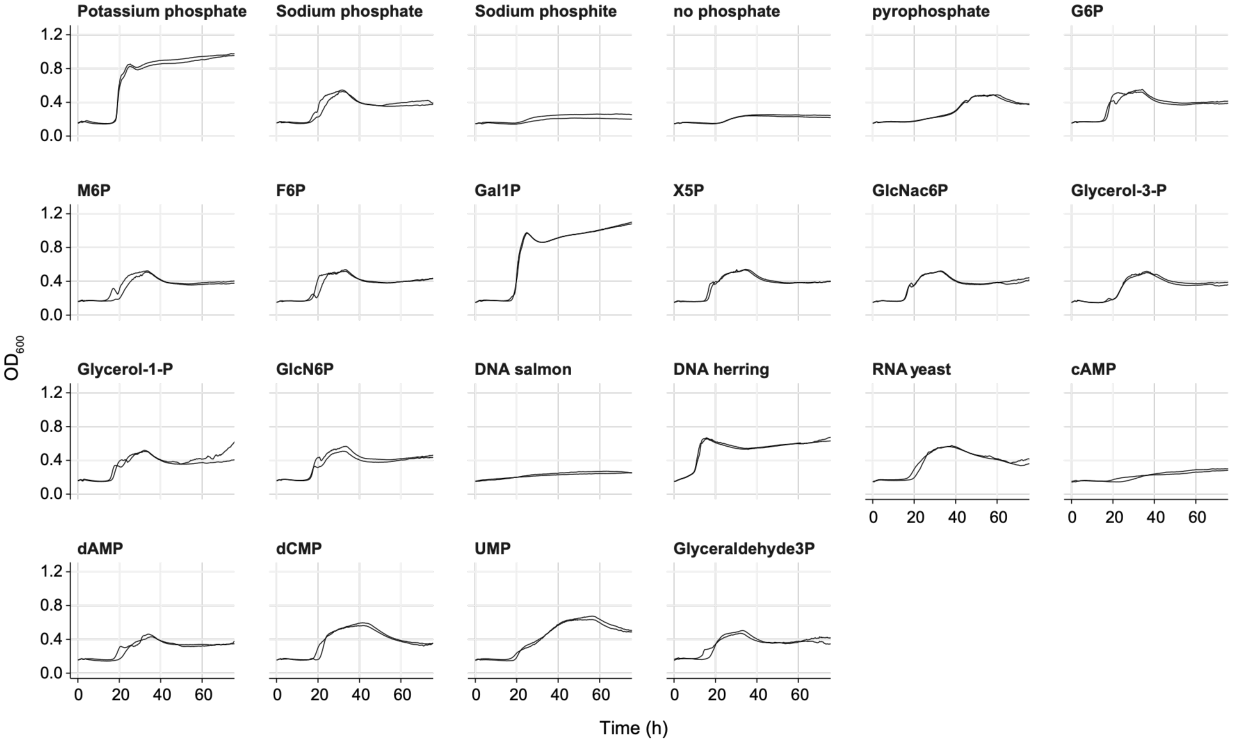


**Figure S7. Growth of *Pv* with different phosphorus sources.** Growth curves of *Pv* in defined medium supplemented with 1 mM of the indicated phosphorus sources: potassium phosphate, sodium phosphate, sodium phosphite, pyrophosphate, glucose-6-phosphate (G6P), D-mannose-6-phosphate (M6P), D-fructose-6-phosphate (F6P), D-galactose-1-phosphate (Gal1P), D-xylose-5-phosphate (X5P), N-acetyl-glucosamine-6-phosphate (GlcNAc6P), glycerol-3-P, glycerol-1-P, D-glucosamine-6-phosphate (GlcN6P), cAMP, dAMP, dCMP, UMP, and glyceraldehyde-3-P. Salmon DNA, herring DNA, and yeast RNA were tested at 1 mg/mL. The no-added phosphate control contained no eternally provided phosphorus source. Growth was monitored by $OD_{600}$ over time, with curves from two replicate cultures shown separately. Most phosphorus-supplemented conditions supported greater growth than the no-added phosphate control, although growth varied substantially among substrates.

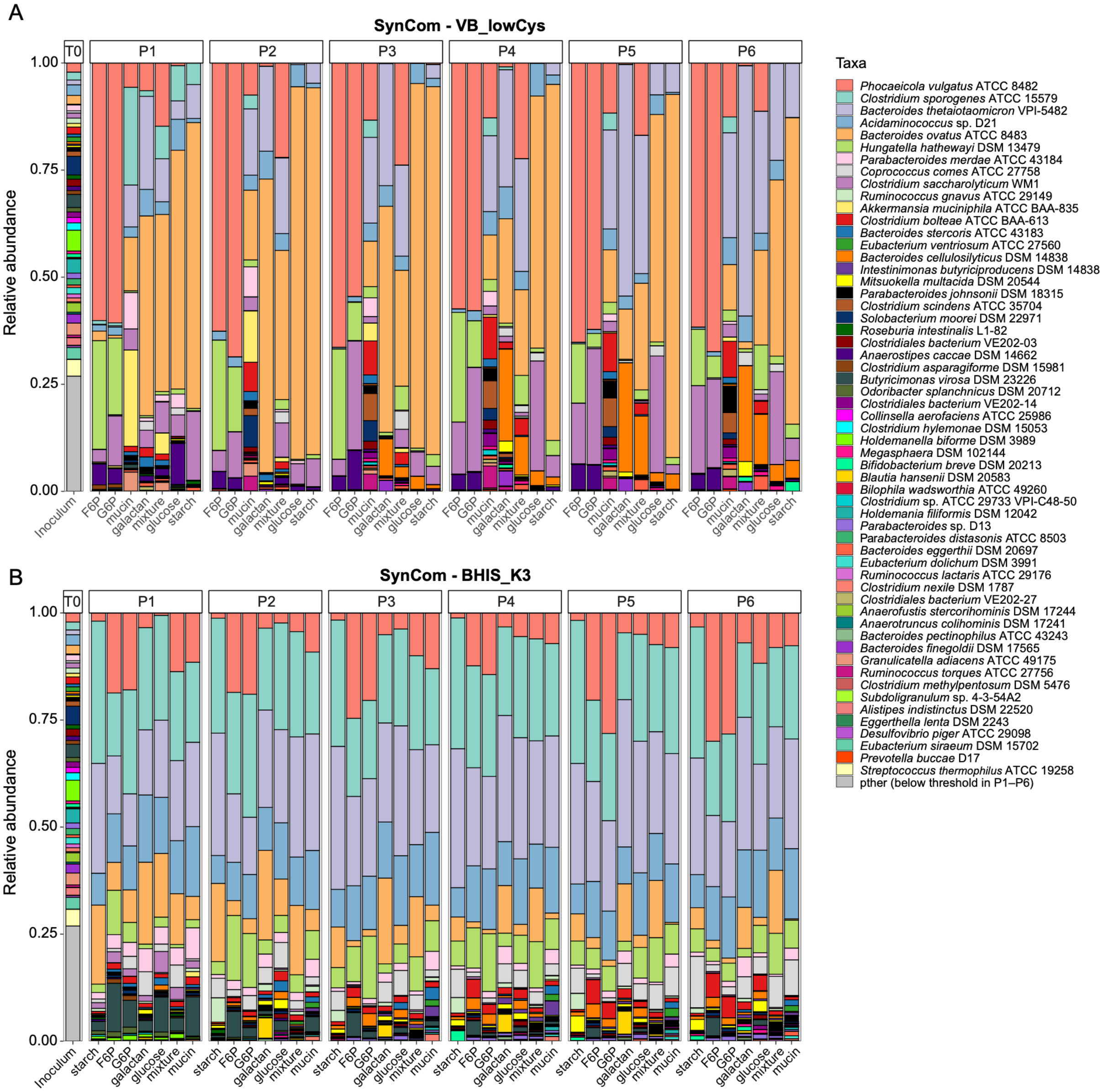


**Figure S8. Changes in synthetic community composition across carbon sources and serial passages.** Relative abundances of 57 taxa that reached at least 0.1% relative abundance in one or more samples across both media. (**A**) Community composition during six serial passages (P1-P6) in defined medium (VB_lowCys) supplemented with several different carbon source conditions. Taxa are ordered according to their relative abundances at P1. The initial inoculum (Time0) is shown at the left; gray represents taxa present in the inoculum that were not detected in subsequent passages. (**B**) Same as in (A), but for communities growth in rich medium (BHIS_K3).
